# Coexisting genomic phenotypes resolve divergent cancer treatment outcomes

**DOI:** 10.64898/2026.12.23.776425

**Authors:** Ionut-Gabriel Funingana, John Ambrose, Luca Porcu, Philip Smith, Patrick Tarpey, Thomas Bradley, Ines Machado, Mireia Crispin-Ortuzar, Marc Tischkowitz, Florian Markowetz, Hana Aliee, Alona Sosinsky, James D. Brenton

**Affiliations:** Cancer Research UK Cambridge Institute, University of Cambridge, Cambridge, UK; Department of Oncology, University of Cambridge, Cambridge, UK; Cambridge University Hospitals NHS Foundation Trust, Cambridge, UK; Bioinformatics Department, Genomics England Ltd, London, UK; Early Cancer Institute, University of Cambridge, Cambridge, UK; East Genomic Laboratory Hub, Cambridge, UK; Department of Genomic Medicine, University of Cambridge, Cambridge, UK

## Abstract

Cancer genomes have multi-layered complexity created by accumulated, overlapping historic footprints of mutagenesis, repair and replication choices, and by chromosomal instability.^1,2^ Tumour-agnostic biomarkers, including *BRCA1/2* alterations and homologous recombination deficiency (HRD), now inform DNA-targeted treatment^3–7^ but capture only part of this genomic history. Treatment outcomes diverge even within the same biomarker group. Here we link clinically validated tumour–normal genome analyses to longitudinal outcomes in a national cohort of 466 participants with high-grade ovarian carcinoma. Biologically informed DNA footprints were integrated through unsupervised multiview learning to resolve 15 integrative genomic factors (IGFs) that represent continuous, coexisting dimensions of each tumour’s cumulative genomic phenotype. Three of the 15 IGFs captured variation in DNA repair products, four were associated with chromosomal instability, and others reflected mismatch repair, clock-like deamination, oxidative damage, APOBEC activity and platinum exposure. *BRCA1*– and *BRCA2*-deficient tumours shared the Pol θ-mediated end joining (TMEJ) factor IGF4, most strongly in *BRCA2* deficiency.^8^ *BRCA1* deficiency was also associated with the short-tandem-duplication (TD) factor IGF7 linked to repair at stalled replication forks.^9^ These repair choices explain *BRCA1*–*BRCA2* outcome divergence. IGF4 robustly identifies an additional group of patients, comprising nearly 20 per cent of the cohort, who have favourable first-line platinum outcomes beyond clinical parameters and homologous recombination deficiency measures. A target trial emulation using real-world data suggests that IGF4 status may modify the benefit of PARP inhibitor maintenance after platinum treatment for first relapse. We recovered these biological patterns in two independent ovarian cancer cohorts and projected new tumours onto a fixed reference learned from tumour genomes collected in a real-world study. IGF4 and IGF7 phenotypes are preserved across pan-cancer, as breast, prostate, pancreatic and other solid tumours with biallelic *BRCA1* or *BRCA2* deficiency share IGF4 regardless of cell of origin, with >2.5-fold stronger enrichment in *BRCA2* than *BRCA1* loss, while TD footprints depend on coexisting *TP53* loss. Together, these results establish a quantitative framework linking phenotypic variation within and across biomarker groups to clinical trajectories and support future tumour-agnostic precision oncology.

## Main

The genomes of cancer cells accumulate overlapping footprints of mutagenesis, DNA repair and replication choices, and chromosomal instability.^1,2^ Together, these footprints represent both specific products and non-specific by-products of mutational processes^10^ and provide a cumulative genomic phenotype that can inform tumour-agnostic precision oncology. Current clinical practice uses binary biomarkers for therapies targeting homologous recombination deficiency (HRD)^3,4,5,6,7,11^ and microsatellite instability (MSI),^12^ with APOBEC mutagenesis proposed as a binary biomarker.^13^ However, alterations in genome maintenance produce multiple tumour phenotypes analogous to complex quantitative traits that are governed by interactions between multiple alleles and environmental influences.^14^ As a result, tumours grouped under the same diagnostic label frequently diverge in sensitivity and resistance to nominated therapies,^5,15,16^ while patients with potentially responsive tumours lacking these canonical labels are missed.^17^

Current biomarkers may fail to capture this important clinical variation for two main reasons. First, they rely on heuristic, biologically agnostic feature catalogues that are modelled independently and cannot identify processes that generate specific products across multiple mutation classes. For example, in high-grade ovarian carcinoma (HGOC), Pol θ-mediated end joining (TMEJ) repairs double-strand breaks in *BRCA1/2*-deficient cells and can generate microhomology-associated deletions and short templated insertions (TINS).^8,18,19^ Concomitantly, aberrant replication restart can generate short tandem duplications in *BRCA1*-deficient cells.^9^ These repair-associated products coexist with patterns of mutagenesis and chromosomal instability within and across histotypes.^2,20^ Second, attempts to model this covariation use supervised classifiers that optimise predictions for a predefined binary target, reducing the extent and compositional balance of repair products to a single threshold.^21^ In addition, unsupervised joint modelling methods^22,23,24^ have not included all biologically informed products and are biased when jointly modelling mutation classes whose frequencies differ by orders of magnitude, allowing high-burden, single-modality processes, such as APOBEC activity, MSI and oxidative damage, to obscure sparser DNA-repair products. Alternative DNA-repair pathways compete to resolve the same damage in a tumour genome and will influence responses to platinum-based chemotherapy, PARP inhibitors (PARPi), or Pol θ inhibitors^25,26^. This may limit simple binary biomarkers for predicting response and may be more informed by a tumour’s position along several coexisting mutational axes.

The key clinical objective is to explain biologically coherent variation across mutation classes that distinguishes genomic phenotypes, rather than simply maximising total variance. Routine whole-genome sequencing (WGS) can capture these complementary layers in a single assay, spanning single-nucleotide variants (SNVs), insertions and deletions (indels), structural variations (SVs), copy-number aberrations (CNAs), extrachromosomal circular DNA (ecDNA) and estimates of T-cell infiltration.^27,28,29^ However, translating this complexity into clinical practice remains an unmet medical need. Without a framework that captures continuous variation—including abundant to rare products—clinical trials of targeted DNA agents such as PARPi, Pol θ inhibitors, or antibody-drug conjugates targeting topoisomerase I cannot distinguish between different combinations or degrees of DNA repair deficiency and may not identify patient populations that derive maximum benefit.

We assembled a national healthcare outcome study of 466 participants with HGOC in the 100,000 Genomes Project (100KGP)^27^ and linked clinically validated tumour–normal WGS analyses to longitudinal real-world treatment and outcome records. We developed an unsupervised multiview representation^30^ of biologically informed substitution, indel, TINS and structural-variant products to infer integrative genomic factors (IGFs) as continuous dimensions of the cumulative genomic phenotype, comparing them with preexisting mutational signatures, measures of chromosomal-scale architectures, T-cell infiltration and clinical parameters. We examined how tumour scores along these axes varied within established biomarker groups and how they related to disease control across successive treatments. We assessed whether IGFs recur across independent ovarian cohorts, if they are invariant to cell of origin by testing all cancers arising in germline *BRCA1/BRCA2* carriers in the 100KGP, and whether this method can be applied to new tumours to support clinical implementation of WGS-informed, tumour-agnostic biomarkers for precision-medicine trials.

## Results

### Real-world trajectories expose heterogeneity beyond driver genes

The National Genomic Research Library (NGRL)^31^, comprising 14,362 participants with tumour–normal whole-genome sequencing (WGS), provides access to a national health care study of clinical-grade WGS linked to longitudinal NHS clinical records. Here, we examined how cumulative genomic phenotypes relate to clinical trajectories and inform outcomes from DNA-targeted treatment in HGOC. We screened NGRL participants using ovarian cancer-specific ICD-10 codes and identified 662 potential ovarian cancer cases. We used an automated longitudinal algorithm to integrate patient journeys, based on diagnoses, treatment, and mortality timelines, to estimate the likelihood that each sample originated from an ovarian tumour, and confirmed ovarian and fallopian tube origin for 623 cases, excluding 39. We then determined the histopathological diagnosis using natural language processing (NLP) of pathology reports of 532 participants, cross-referenced with ICD-O-3 reported codes and case report form fields, and after adjudication across these data identified 466 participants with HGOC diagnosis from all seven Genomic Laboratory Hubs: 387 high-grade serous carcinomas (HGSC), 49 ovarian clear-cell carcinomas (OCCC), 11 high-grade endometrioid carcinomas, and 19 carcinosarcomas (Fig. 1a; Extended Data Fig. 1a–e). The median age at diagnosis was 65 years (IQR 56–72), median diagnosis year was 2017 (IQR 2016–2018), and median follow-up was 74.9 months (95% CI 73.1–77.6); follow-up completeness was 96.4% in the 462-participant overall-survival (OS) analysis population. The cohort included 104 participants (22.3%) who received PARPi after second-line chemotherapy and only 10 participants (2.1%) who received first-line PARPi (Extended Data Fig. 1g). Tumour samples were collected at different clinical time points, including untreated at diagnosis (n = 259), after neoadjuvant chemotherapy (NACT, n = 178) and at relapse (n = 47), reflecting the real-world design of the study (Fig. 1b; Extended Data Fig. 1c). We processed 484 tumour–normal pairs with the clinically validated Cancer Genome Analysis pipeline (median sequencing depth: 96×/32×). Most tumours were fresh-frozen (459, 94.8%); 419 (86.6%) used PCR-free libraries, and 380 (78.5%) had >30% purity.

**Fig. 1.**
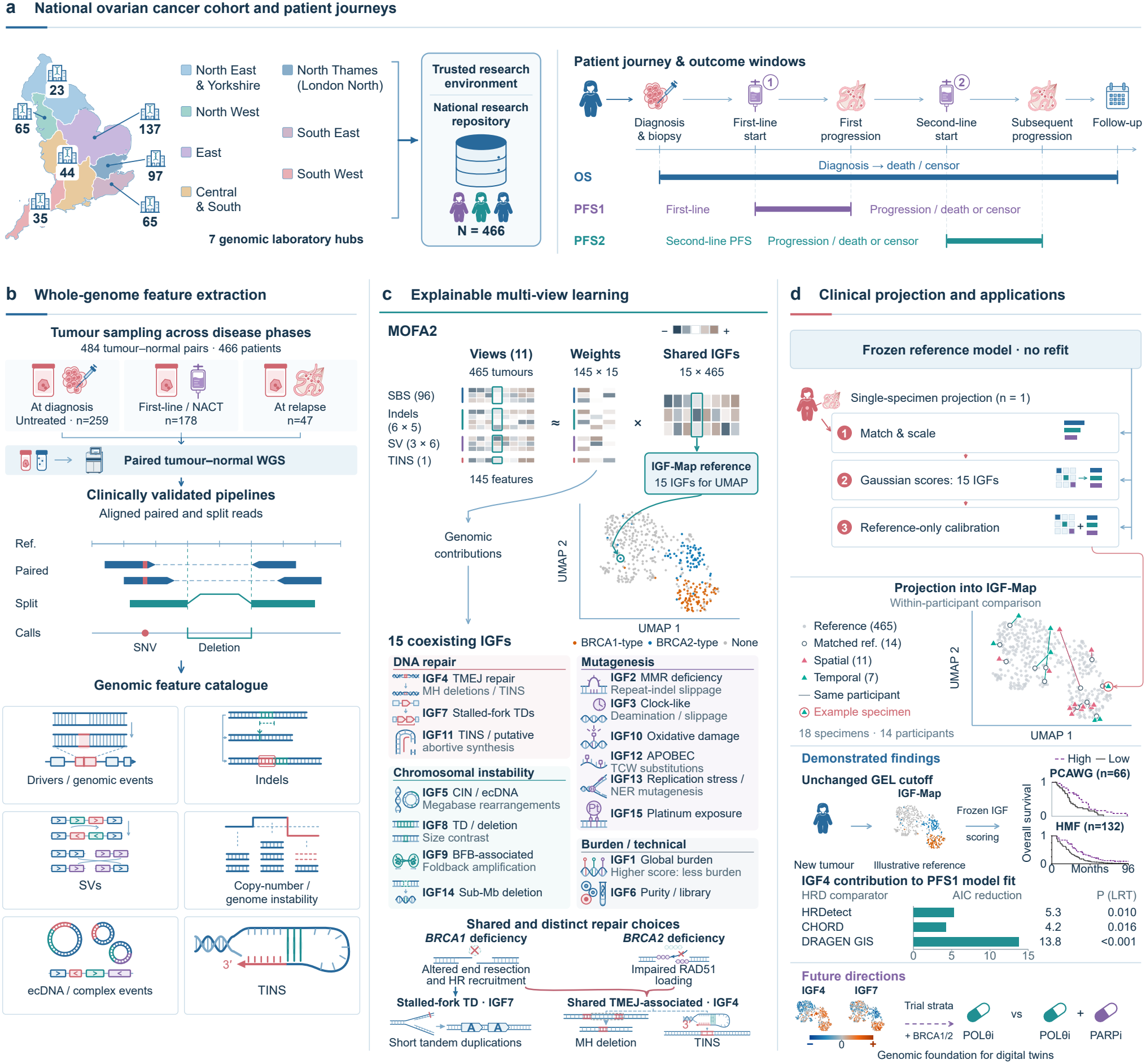
A national whole-genome reference linking ovarian cancer genomes to clinical trajectories. **a**, The cohort comprises 466 participants with high-grade ovarian carcinoma from seven NHS Genomic Laboratory Hubs. We measured overall survival (OS) from diagnosis and progression-free survival from first-line (PFS1) and second-line (PFS2) treatment initiation, respectively. **b,** Whole-genome sequencing covers 484 tumour–normal pairs: 259 untreated diagnostic, 178 first-line/neoadjuvant-chemotherapy and 47 relapse specimens. The first-line category includes treated primary surgical and on-treatment specimens. c, Multi-Omics Factor Analysis v2 integrates 145 features across 11 views in 465 representative tumours. All 15 continuous, coexisting integrative genomic factors (IGFs) define the UMAP reference: repair (4/7/11), chromosomal instability (5/8/9/14), mutagenesis (2/3/10/12/13/15), burden (1) and technical variation (6). Higher IGF1 indicates less burden. Conceptual model of double-strand break (DSB) repair in tumours with *BRCA1* or *BRCA2* loss and the expected whole-genome footprints. Repair cartoons are schematic. **d,** Frozen-model projection yields 15 Gaussian scores without refitting. Red dot represents how an “n = 1” sample can be processed through the IGF pipeline. Highlighted triangles represent the 18 additional specimens from 14 reference participants (11 spatial, 7 temporal). Grey points: 465 references. Outlines: 14 matched references. Links join same-participant specimens. Stacked Kaplan–Meier plots compare PCAWG (Pan-Cancer Analysis of Whole Genomes; n = 66) and HMF (Hartwig Medical Foundation; n = 132) OS using the frozen Genomics England IGF4 threshold. Ticks indicate censoring (full analyses, Fig. 6). PFS1 bars show Akaike information criterion reductions (reduced − full) after adding continuous IGF4 and HRD assays in matched histotype-stratified Cox models adjusted for time-interaction, clinical and molecular factors. Each HRD comparator is indicated as HRD (full analyses, Fig. 5h). IGF-guided trials of Pol θ inhibitors, with/without PARP inhibition, and patient-specific models are proposed future applications. UMAP, uniform manifold approximation and projection; HRD, homologous-recombination deficiency.

We identified 70,000 high-confidence protein-affecting somatic SNVs and small indels (median, 144), a median of 178 somatic SVs (range, 1–1,159), and 6.28 million gene-containing segmented somatic CNAs (range, 13,000–15,000). Using clinical guidelines, we classified 1.6% of tumour SNVs and 0.16% of germline variants as oncogenic or pathogenic. Of genes with known mechanisms of action, 734 had qualifying alterations: 312 oncogenes, 368 tumour suppressors, and 54 dual-role genes. Among 459 participants with evaluable annotations, 62 (13.5%) had *BRCA1* inactivation and 34 (7.4%) had *BRCA2* inactivation. We classified tumours as HRD and HRP using three algorithms: CHORD, HRDetect and DRAGEN genomic instability score (GIS)^21,32,33^. Of 441 CHORD-classified participants (with 25 additional tumours, including MSI-high cases, flagged as indeterminate), 156 (35.4%) were HRD and 285 (64.6%) were HRP. These overlapping gene– and signature-defined groups allowed us to investigate the variation in genomic footprints across established biomarker categories (Fig. 2).

**Fig. 2.**
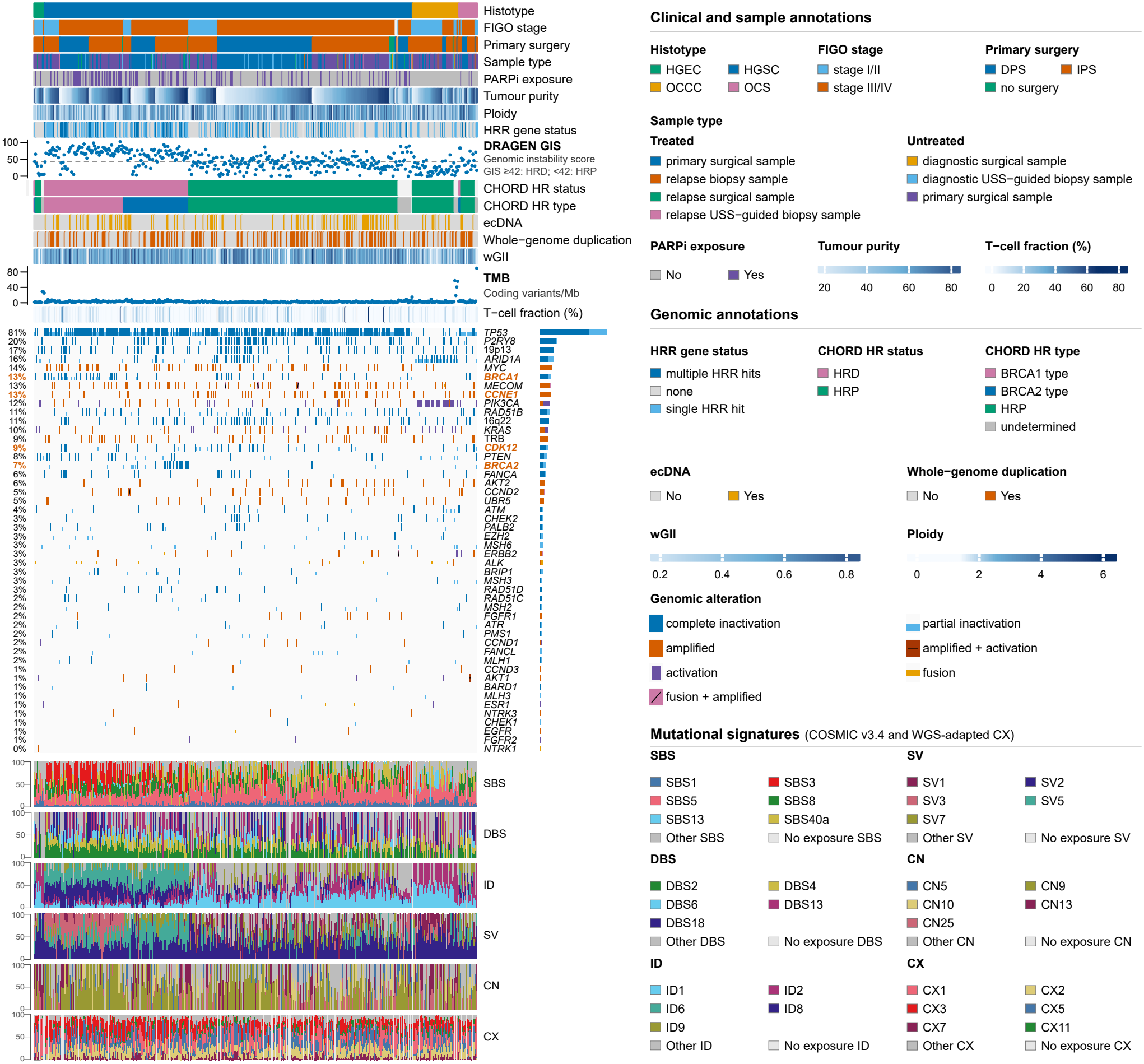
Integrated driver alterations and mutational footprints reveal genomic diversity within repair classes. OncoPrint of 466 representative tumours, one per participant with high-grade ovarian carcinoma, aligned with clinical and genomic annotations. Columns are ordered by histotype and repair classification. Upper tracks show histotype, FIGO stage, primary surgery, sampling context, PARP inhibitor (PARPi) exposure, tumour purity, ploidy and homologous-recombination repair (HRR) gene status. Additional tracks show the DRAGEN genomic instability score (GIS), CHORD homologous-recombination status and *BRCA1/BRCA2* type, extrachromosomal DNA (ecDNA), whole-genome duplication, weighted genome instability index (wGII), tumour mutational burden (TMB; somatic coding variants per megabase) and estimated T-cell fraction. The dashed line in the GIS track marks 42: GIS ≥42 and <42 define the displayed GIS-based HRD and HRP categories, respectively. The alteration matrix distinguishes complete or partial inactivation, amplification, activation, fusion and combined events in selected genes and genomic regions. Percentages on the left give the proportion of displayed tumours with any indicated alteration. Bars on the right summarise alteration types. HRR single/multiple-hit categories count altered HRR genes, not alleles. Orange gene names highlight selected repair and cell-cycle genes. Bottom tracks show within-tumour relative signature exposures (%) for COSMIC v3.4 single-base substitutions (SBS), doublet-base substitutions (DBS), indels (ID), structural variants (SV) and copy-number changes (CN), together with WGS-adapted CX copy-number signatures. Selected signatures are coloured individually; remaining signatures are grouped as Other, and No exposure is shown separately. Relative exposures describe the composition within each class. HGSC, high-grade serous carcinoma; OCCC, ovarian clear-cell carcinoma; HGEC, high-grade endometrioid carcinoma; OCS, ovarian carcinosarcoma; HRD/HRP, homologous-recombination deficient/proficient; IPS/DPS, immediate/delayed primary surgery; USS, ultrasound scan.

We first tested relationships among all genes with an oncogenic alteration using a pairwise co-occurrence and mutual exclusivity analysis in 380 HGSC and 49 OCCC cases (with 139 gene pairs passing false-discovery-rate [FDR] correction in HGSC; Extended Data Fig. 2a,b). In HGSC, we observed the expected separation between *BRCA1* or *BRCA2* deficiency and *CCNE1* amplification^34^ (*BRCA1*–*CCNE1 P* = 3.17 × 10⁻⁵; Benjamini–Hochberg [BH]-corrected q ≤ 0.05; *BRCA1*–*BRCA2* and *BRCA2*–*CCNE1 P* = 0.002 and 6.49 × 10⁻⁴; BH-corrected q > 0.05). In contrast to previous studies, we observed co-occurrence between *BRCA1*–*CDK12* (P = 0.033; BH-corrected q > 0.05) and mutual exclusivity between *BRCA2* and *CDK12* (P = 0.031; BH-corrected q > 0.05) (Extended Data Fig. 2a). In OCCC, *PIK3CA*–*KRAS* and *ARID1A*–*CCNE1* were mutually exclusive (P = 0.022 and 0.034; both BH-corrected q > 0.05), and *TP53*–*CCNE1* was co-occurring (P = 0.003; BH-corrected q > 0.05) (Extended Data Fig. 2b).

As HGSC has high CNA burden, we performed copy-number driver discovery in 400 HGSC samples to test whether recurrent gains and losses could be attributed to single-gene effects. We identified 49 significant gain regions and 143 significant loss regions (regional BH-corrected q < 0.05; Extended Data Fig. 2c). Although these regions contained known drivers, they did not establish which genes support cellular fitness. We investigated the focality of these regions in a separate participant-weighted analysis of the copy-number intervals. The median lengths of gains and losses were 1.96 and 0.57 Mb, respectively (380 participants with gains; 383 with losses; 3.35-fold longer gains on a log₁₀ scale, 95% CI 2.88–4.22, q = 8.94 × 10⁻³⁰; Extended Data Fig. 2e). 94.5% (95% CI 93.8–95.3%) of the median within-participant fraction of gains did not meet criteria for high-level amplification (CN > 2 × ploidy + 1; Methods; Extended Data Fig. 2d). The median within-participant fractions encompassing at least two reported gene symbols were 88.7% for gains and 70.6% for losses, with a paired difference of 16.8 percentage points (95% CI 13.7–21.3; q = 2.54 × 10⁻⁴²; Extended Data Fig. 2f). These results suggest that copy-number changes shape tumour evolution through combined gene-dosage effects and ploidy-dependent selection alongside passenger genes and thus accumulate asymmetrically as a by-product of the driving mutational processes.^35^ We hypothesised that identifying these driving mutational processes required modelling the constellation of DNA products they generate.

### Mutational footprints vary within and across biomarker groups

To characterise how the composition of specific mutation products vary across HGOC, we derived all signature classes from the COSMIC v3.4 catalogue^1,36,37^ and complementary chromosomal instability signatures (CX)^2^. We first focused on possible variation within categories defined by prior HRD measures or by *BRCA1/2* status. Inspection of the genomic landscape using an oncoprint plot showed unexpected variation in some HRD signatures, particularly SBS3 and SV3 (Fig. 2). To provide a more sensitive representation for both high and lower prevalence classes, we generated z-scores of the ten most prevalent exposures within each mutation family, supplemented by predefined signatures of biological interest (Fig. 3a). This confirmed the expected moderate prevalence of clock-like^38^ and HRD signatures, as well as activity of less prevalent signatures, including oxidative-damage-associated SBS18^39^ and mismatch-repair-deficiency-associated SBS44^1,36^ in subsets of both HGSC and OCCC tumours (Extended Data Fig. 3c). These findings suggest that HGSC and OCCC share a common background of clock-like mutagenesis. Oxidative damage and mismatch repair deficiency appear to leave additional footprints in subsets of both histotypes, more often in OCCC than in HGSC.

**Fig. 3.**
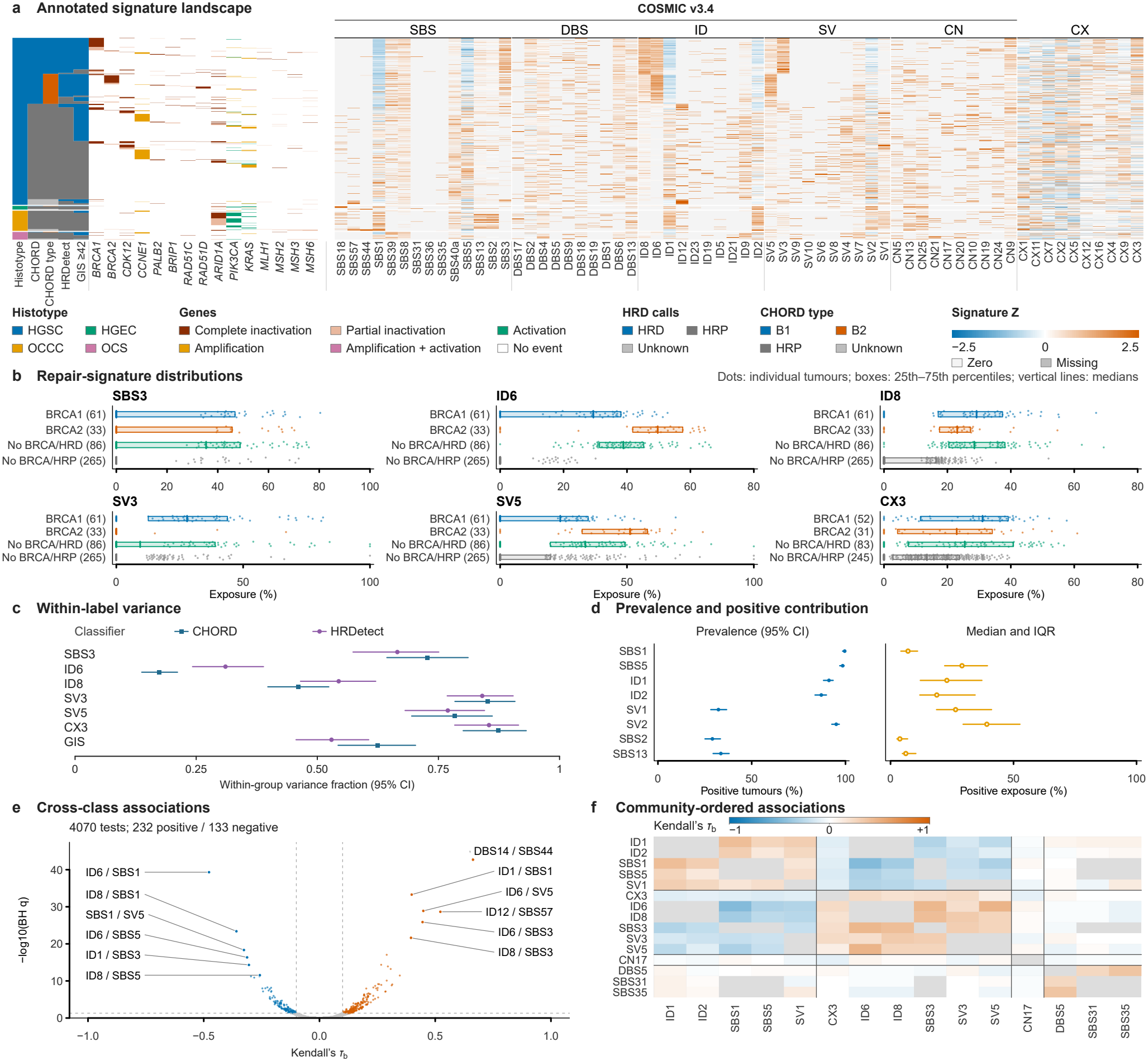
Mutational-signature relationships reveal complementary genomic footprints within repair classes. **a**, Across 465 representative tumours, we show the ten most prevalent signatures per family together with prespecified signatures of interest (64 signatures in total). Prevalence is the proportion of measured tumours with fitted exposure above zero. Colours show log1p-exposure Z-scores clipped at ±2.5. COSMIC v3.4 covers SBS/DBS/ID/SV/CN; CX uses a separate framework. DRAGEN genomic instability score (GIS) calls HRD at ≥42. b, Repair-signature exposures. *BRCA1/BRCA2* groups indicate recorded complete/partial inactivation of that gene without recorded inactivation of the other, independently of CHORD. No BRCA/HRD and No BRCA/HRP lack recorded *BRCA1/BRCA2* inactivation and differ by CHORD. Respective n = 61/33/86/265 (SBS3/ID6/ID8/SV3/SV5), or 52/31/83/245 (CX3). Dual-BRCA/unresolved groups are omitted. Dots: tumours; boxes: interquartile ranges; vertical lines: medians. Percentage axes are feature-specific. c, Within-group/total sums-of-squares fractions for seven measures, with bootstrap 95% confidence intervals (CIs). Teal squares: CHORD; purple circles: HRDetect. Denominators comprise available observations with known HRD/HRP classification separately for each measure/classifier. Higher fractions indicate less separation of category means. These descriptive summaries are not out-of-sample prediction or independent classifier validation; genomic inputs may overlap the measures. d, Eight prespecified background/APOBEC signatures. Left: prevalence (>0 exposure among measured tumours), Wilson 95% CIs. Right: median/interquartile range among positive tumours. Relative exposures are not absolute burdens. **e,** Cross-family Kendall τ-b associations: pairwise-complete, two-sided asymptotic tests; Benjamini–Hochberg correction across 4,070 estimable tests. Dashed thresholds |τ-b| ≥0.10 and q <0.05 identify 232 positive/133 negative associations; others are grey. Six labels per sign rank by q, then absolute τ-b. **f,** Fifteen signatures ordered by positive-network communities. Blue/orange: negative/positive Kendall τ-b; grey: no displayed estimate. Communities describe cohort associations. SBS/DBS, single/doublet-base substitutions; ID, small insertions/deletions; SV, structural variants; CN, copy-number alterations; HRD/HRP, homologous-recombination deficient/proficient; B1/B2, CHORD *BRCA1/BRCA2* type; HGSC, high-grade serous carcinoma; HGEC, high-grade endometrioid carcinoma; OCCC, ovarian clear-cell carcinoma; OCS, ovarian carcinosarcoma.

We then examined the distributions of repair signatures within and across established HRD groups (Fig. 3b). *BRCA2*-deficient (*BRCA2*d) tumours showed higher contributions from microhomology-associated deletions (ID6) and the deletion-rich structural signature SV5, whereas *BRCA1*-deficient (*BRCA1*d) tumours showed higher exposure to the short-duplication signature SV3, with no significant difference in SBS3, ID8 or CX3 (all BH-corrected q < 0.001; Fig. 3b). These signatures were also active in tumours without recorded *BRCA1/2*d. We asked how much variation in these repair products remained unresolved within binary HRD groups. CHORD and HRDetect strongly separated ID6 and DRAGEN GIS between HRD and HR-proficient (HRP) groups (Extended Data Fig. 3a). However, 66.5–87.4% of the variance in SBS3, SV3, SV5 and CX3 exposure remained within their categories. This contrasted with 17.3% and 31.0% of ID6 variance for CHORD and HRDetect, respectively (Fig. 3c). This may reflect that Pol θ-mediated end joining (TMEJ) generates deletions with microhomologies, (captured in the ID6 signature) whereas stalled replication forks in *BRCA1*-deficient cells generate small tandem duplications (captured in the SV3 signature).^1,9,18,40^ These results show that although TMEJ-mediated deletions with microhomologies inform the binary HRD classification, regardless of *BRCA1/2*d status, other repair-process products show substantial residual variation within and across HRD and HRP categories, including OCCC tumours.

This analysis also identified less prevalent biological processes that can substantially contribute to tumour evolution. For example, APOBEC-associated cytosine substitutions (SBS2 and SBS13)^41^ were observed in 135/465 and 156/465 tumours (positive-only median exposures 3.8% and 6.2%), and oxidative-damage signature SBS18 in 26/465 (median 15.6%). We also identified platinum chemotherapy^42^ (SBS35; 6/465 tumours), mismatch-repair deficiency (SBS44; 10/465) and defective MUTYH base-excision repair (SBS36; 2/465) as accounting for large shares of substitution profiles when present (positive-only median exposures 30.8%, 36.0% and 21.6%; Fig. 3d; Extended Data Fig. 3c).^1,36^ We assessed the co-variation between mutagenic signatures and clock-like signatures and observed that SBS2, SBS13 and SBS18 had lower exposure than SBS5 (all paired-test BH-corrected q < 3 × 10⁻⁷³). The difference with SBS1 depended on whether we considered all tumours or only jointly positive tumours.

We performed a cross-family correlation analysis to test whether products of mutational processes co-varied across mutation classes. Kendall’s tau (|τb|) identified 365 significant associations among 4,070 estimable pairs out of 11,711 candidate pairs: 232 positive and 133 negative (q < 0.05; |τb| ≥ 0.10; Fig. 3e). Positive associations connected complementary HRD (SBS3, ID6, ID8, SV3, SV5 and CX3), endogenous (SBS1, SBS5, ID1, ID2 and SV1) and platinum-associated (DBS5, SBS31 and SBS35)^42^ products across classes. Conversely, SBS1 correlated negatively with ID6, SV5 and ID8, consistent with proportional dilution of clock-like substitutions in tumours with high repair-associated mutation loads, whereas CN17 showed little covariation with SBS3 or ID6 (Fig. 3e). We then clustered positive associations into a network, connecting 97 signatures across seven communities (with five to nine communities across settings; Fig. 3f). The most robust network was the repair module of SBS3, ID6, ID8, SV3, and SV5 (co-segregated in all 100 bootstrap networks). This was followed by the platinum-associated network of SBS35–DBS5 and SBS31–DBS5 (Extended Data Fig. 3d). We quantified the number of biologically informed repaired products across each genome. Their median counts per genome were 2 for TINS (IQR 1–4); 5 (IQR 3–17) and 19 (IQR 11–41) for 1–10-kb and 10–100-kb tandem duplications (TDs), respectively; and 8 (IQR 4–31) and 28 (IQR 14–104) for deletions with ≥5-bp and 2-bp microhomologies, respectively. These counts were modest compared with the thousands of substitutions observed across the genome (Extended Data Fig. 3e–g).

Together, these results show that mutational processes generate cross-class coordinated variation in their products, which class-specific mutational signatures do not capture. A second important observation was that underlying repair products differ in magnitude across classes and sequence lengths.

### Multiview learning resolves 15 coexisting genomic phenotypes

We therefore reasoned that a joint representation using comparable scales of biologically informed products could resolve the continuous, coexisting dimensions of the cumulative genomic phenotype. Previous joint modelling approaches did not integrate all repair products and relied on non-negative or compositional representations that could not contrast opposing repair products along a single axis.^22,23,24^ To overcome these limitations, we selected 465 representative HGOC samples and organised 145 biologically informed mutation-count products into 11 class-specific feature matrices, or ‘views’: one SBS96 context view, six context-defined indel views, one TINS view and three size-resolved SV views. Each view described the same tumours through a different family of DNA products.

We applied Multi-Omics Factor Analysis v2 (MOFA2), an unsupervised, linear, multiview Bayesian factor-analysis method,^30^ to identify recurring patterns of variation across these matrices (Fig. 4a). The resulting axes of variation therefore describe the history of accumulated products as integrative genomic factors (IGFs) (Fig. 4a; Z matrix). Each IGF is explained by a shared set of feature weights assigned to the product pattern, while each tumour receives a score specifying its position along each IGF. Weight magnitudes indicate the contributions of individual products, while their relative signs distinguish products that vary together from those that vary in opposite directions (Fig. 4a; W matrix). Each tumour has a combination of IGF scores that approximates its measured mutation profile. Therefore, every tumour occupies a position along every IGF, allowing several genomic phenotypes to coexist within one genome. These coordinates describe accumulated mutational products and provide a quantitative representation of variation within and across diagnostic labels.

**Fig. 4.**
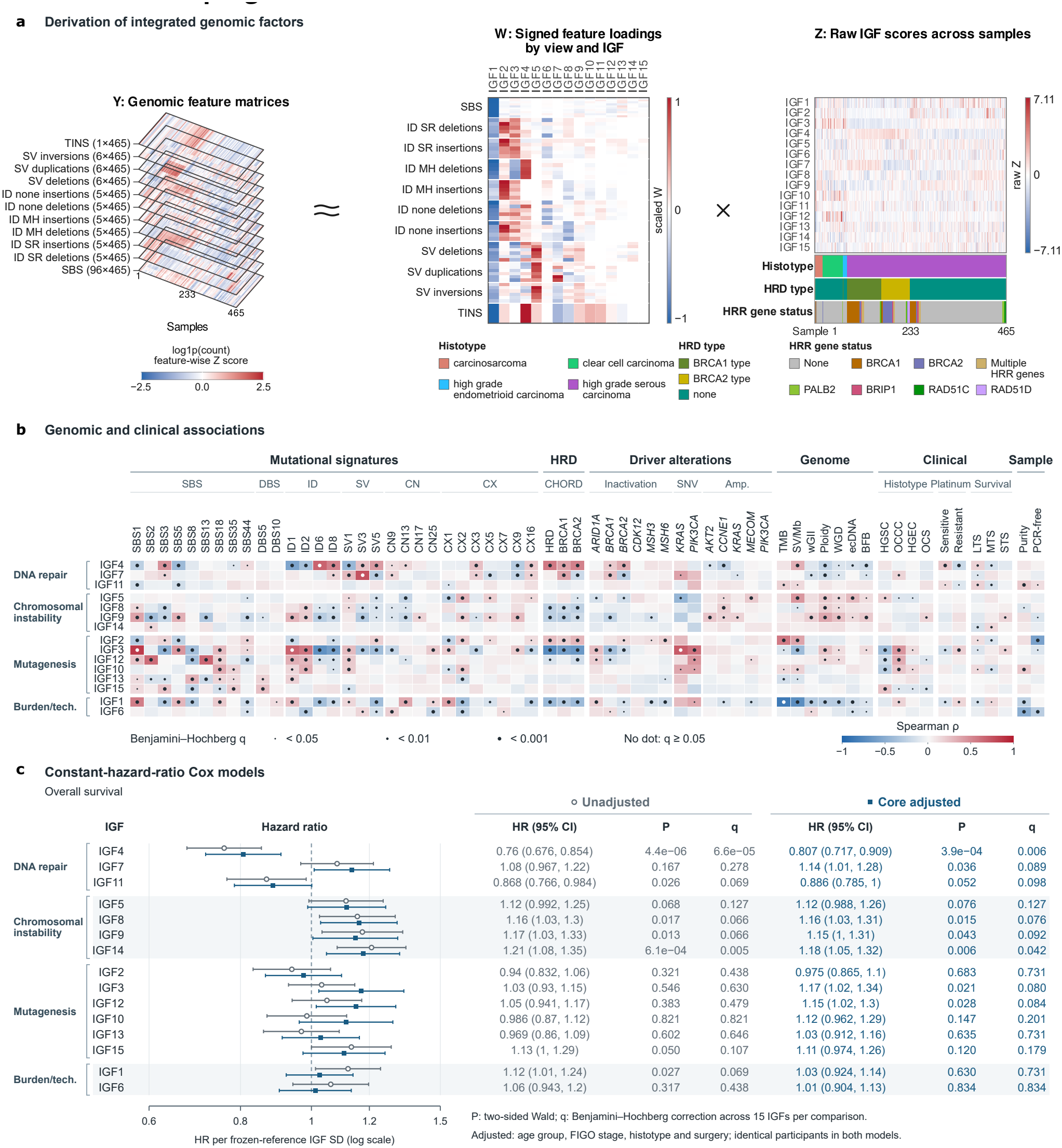
Integrative genomic factors connect mutational products, biological annotations and prognosis. **a**, MOFA2 factorisation (Y ≈ WZ) of 145 log1p-transformed, feature-standardised genomic count features across 11 views in 465 representative tumours into 15 integrative genomic factors (IGFs). Heatmaps show signed, scaled loadings (W) and raw scores (Z), with histotype, CHORD type and repair-gene annotations. **b,** Spearman associations of 15 IGFs with 63 annotations, grouped by factor family. Colour indicates signed ρ (−1 to +1). Increasing dot sizes denote 0.01 ≤ q < 0.05, 0.001 ≤ q < 0.01 and q < 0.001; no dot denotes q ≥ 0.05. Binary annotations use 0/1 indicators and 9,999 label permutations; continuous tests use asymptotic *P* values. All tests are two-sided, with Benjamini-Hochberg false-discovery-rate correction across 945 comparisons (q). Available observations number 465 except CX (423), TMB/SV load per Mb/wGII (453), purity (463), ecDNA (462), and activating *KRAS* (47) or *PIK3CA* (57) SNVs. c, Constant-hazard-ratio overall-survival associations from separate unweighted, delayed-entry Cox models. Grey circles and blue squares show unadjusted and M1-adjusted estimates on identical participants; M1 includes diagnosis-age group, reduced FIGO stage, histotype and surgery. Hazard ratios are per frozen-reference IGF standard deviation, with analytic 95% Wald confidence intervals on a logarithmic axis. Two-sided Wald *P* values are corrected across 15 IGFs separately per comparison using Benjamini-Hochberg q values. Factor order matches b. After clinical adjustment, higher IGF4 scores were associated with lower mortality (HR 0.807, 95% CI 0.717–0.909, q = 0.006) and higher IGF14 scores with higher mortality (HR 1.18, 95% CI 1.05–1.32, q = 0.042). SR, short repeat; MH, microhomology; TINS, templated insertions; TMB, tumour mutational burden; SV, structural variant; wGII, weighted genome instability index; ecDNA, extrachromosomal DNA.

To select the winning model, we used a grid search across 108 models across four view configurations, three count transformations, three factor numbers (10, 12 and 15) and three initialisation seeds (Extended Data Fig. 4a). Model selection maximised the equally weighted mean reconstruction of TINS and the three SV views, subject to maximum inter-factor |r| < 0.5, where r is Pearson’s correlation between tumour-level factor scores (Extended Data Fig. 4a,b). Variance explained metrics (R²) quantified how much of the variation in the transformed feature measurements was represented.

The final selected model had 15 IGFs obtained from log(1 + count) transformation and used feature-wise standardisation for scaling. It explained a mean R² of 73.9% across all 11 views, including 95.1% for SBS, 94.2% for microhomology deletions and 65.3–88.5% across the other five indel views. Mean reconstruction across TINS and SVs was 61.2%: 55.2% for TINS, 72.8% for deletions, 65.2% for duplications and 51.6% for inversions, with maximum between-factor |r| = 0.243 (Extended Data Fig. 4c,e,f; Supplementary Data 2). Target reconstruction increased from 52.7% at 10 factors and 55.0% at 12 factors to 61.2% at 15 factors, while corresponding dimensions were retained across models (median absolute score correlations of 0.993 and 0.982, respectively; Extended Data Fig. 4d,e).

We interpreted the resulting IGF-map in three stages. First, for each IGF we selected the constellation of products with the strongest positive and negative weights across the views with the highest R² at the view level. We interpreted the aetiology of each IGF based on the agreement between the product constellation and published experimentally established process-to-product relationships. Second, we tested the internal validity of the assigned IGF aetiology using correlations with held-out driver alterations, COSMIC and CX signatures, chromosomal architectures, tumour mutation burden (TMB), histotypes and clinical response. Third, we tested whether tumour scores were associated with survival (Fig. 4c; Supplementary Data 3). This approach organised the 15 IGFs into four domains: global burden or technical variation, DNA repair, chromosomal instability (CIN), and mutagenesis (Fig. 4b; Extended Data Fig. 5a–d).

First, we isolated two IGFs associated with global mutation burden and sample-preparation artefacts. IGF1 had negative weights across all 145 features and explained 85.3% of transformed SBS-count variance. IGF6 had negative weights across short-repeat and non-repeat deletion indels. Their associations with TMB/SV load and purity/library preparation, respectively, showed that MOFA2 can prevent abundant substitutions from obscuring sparser product representation (Fig. 4a,b; Extended Data Fig. 5d).

We identified three orthogonal DNA-repair phenotypes. IGF4 (TMEJ repair) had positive weights across all five microhomology-deletion length bins, ≥5-bp non-repeat deletions, TINS, <10-kb deletions and short 1–10-kb tandem duplications (Extended Data Fig. 5a). This captured the full spectrum of biologically described reaction products, including microhomology deletions, snap-back TINS, and short tandem duplications, generated when Pol θ resolves resected double-strand breaks and collapsed replication forks.^8,18,43^ In agreement, IGF4 correlated strongly with HRD mutational signatures but correlated more strongly with *BRCA2*d than *BRCA1*d.

IGF7 (stalled-fork TD) had positive weights in small TDs ranging from 1 to 100 kb, and negative weights in TINS, deletions with ≥3 bp of microhomology, and deletions and inversions ranging from 1 to 100 kb. The size of TDs with the highest positive weight included the ∼11-kb tandem duplication phenotype (TDP) associated with stalled-fork replication restart in *BRCA1*d.^9,44^ IGF7 correlated positively with short-duplication SV3, CHORD *BRCA1*-type probability,^32^ and *BRCA1*d, but negatively with *BRCA2*d, deletion-rich SV5, and CHORD *BRCA2*-type probability, with no correlation with overall CHORD HRD probability (Extended Data Fig. 5a). Neither IGF4 nor IGF7 was confounded by tumour purity or library preparation (BH-corrected q > 0.05).

IGF11 (TINS abortive synthesis) combined positive weights for TINS, small 1–4-bp non-repeat deletions and short <10-kb inversions in the absence of microhomology deletions. This was consistent with observations of foldback or snap-back template synthesis that aborts^18^ prior to microhomology synapsis and resolves via blunt-end joining. Together, IGF4, IGF7 and IGF11 resolved competing repair choices between productive Pol θ end joining at resected breaks, stalled-fork duplication restart and microhomology-independent abortive synthesis (Fig. 1c; Fig. 4a,b; Extended Data Fig. 5a).

We then compared the DNA-repair phenotypes against the orthogonal features of chromosomal instability (CIN). Both repair factors IGF4 and IGF7 correlated positively with the LOH-associated copy-number signature CX3 and negatively with whole-genome doubling (WGD), overall ploidy, breakage–fusion–bridge (BFB) cycles, and the replication-stress signature CX9.^2^ IGF4 was also negatively correlated with ecDNA and with *CCNE1* or *AKT2* amplification, whereas IGF7 was negatively correlated with genome-wide copy-number instability (wGII). Together, these findings revealed a macro-evolutionary divergence between local kilobase-scale double-strand break rescue and WGD-buffered chromosome restructuring (Fig. 4b; Extended Data Fig. 5a,b).

Four IGFs captured distinct mutational processes of CIN. IGF5 (CIN and ecDNA) showed positive weights for deletions, duplications and inversions, peaking at 1–10 Mb (explaining 21.6–25.4% of their view variance), together with a positive weight for TINS. IGF8 (TD and deletion size contrast) contrasted larger 0.1–10-Mb deletions with short <1-kb deletions and insertions while opposing sub-100-kb duplications against 0.1–10-Mb duplications. The TD size spanned both duplication modes of ∼231 kb (*CCNE1*/*FBXW7*) and ∼1.7 Mb (*CDK12*).^44^ IGF9 (BFB foldback amplification)^45^ combined sub-kilobase and 1–10-kb foldback-scale inversions, 1–10-Mb deletions and collateral bridge-breakage CpG transversions (N[C>G]G) while opposing 1–100-kb duplications. All three megabase CIN factors (IGF5, IGF8 and IGF9) correlated positively with WGD, higher ploidy, and proximal 19q12 *CCNE1* amplification, showing that *CCNE1* amplification arises through multiple evolutionary routes via circular ecDNA (IGF5), tandem duplication (IGF8), or BFB cycles (IGF9).^46^ Both IGF5 and IGF9 were associated with wGII, but IGF5 correlated strongly with SV load and circular ecDNA, where its positive TINS weight aligns with experimental evidence that Pol θ-mediated end joining (TMEJ) circularises and maintains ecDNA amplicons^47^ by leaving TINS at circularisation junctions. Conversely, IGF9 correlated strongly with BFB cycles and was the only factor associated with distal 19q13.2 *AKT2* amplification, potentially because progressive 19q BFB cycles sweep across the chromosome arm to co-amplify distal *AKT2* alongside proximal *CCNE1*. Finally, IGF14 (sub-megabase deletion CIN) contrasted 0–1-Mb interstitial deletions (peaking at 10–100 kb) and T>G/T>A substitutions against more extreme >10-Mb deletions, a pattern consistent with local DNA loss at fragile sites under replication stress (Extended Data Fig. 5b). IGF14 scores correlated negatively with long-term survival (LTS; Fig. 4b; Extended Data Fig. 5b).

We also identified six mutagenic phenotypes associated with endogenous and chemotherapy exposure processes. IGF2 (MMRd) showed positive weights for 1-bp repeat indels and microhomology-annotated insertions, reflecting replication slippage in MMRd.^48^ IGF3 (clock-like deamination and slippage), which is age related, captured positive weights for CpG C>T substitutions (N[C>T]G) and repeat indels, and negative weights for microhomology deletions and 1–10-kb deletions/duplications, suggesting that mitotic deamination/slippage and HRD-associated repair are opposing processes.^38^ IGF12 (APOBEC) showed high positive weights for TCW C>T/C>G substitutions (W = A or T) and 10–1,000-kb TD weights, but a lower positive weight for 1-bp repeat insertions. This arises from APOBEC3A/B deaminating single-stranded lagging-strand templates at stressed replication forks, leading to abasic-site cleavage that triggers fork collapse and template-switched TDs.^41,49^ IGF10 (oxidative damage)^39^ showed positive weights in C>A (G[C>A]A; +0.150) and T>G (G[T>G]C and C[T>G]T) substitutions, TINS and short-tandem-repeat insertions, whereas IGF13 (replication-stress and NER mutagenesis)^50,51^ had positive weights in C>A substitutions and negative weights in T>G and CpG transversions. IGF15 (platinum exposure) showed positive weights for platinum-induced substitutions C[C>T]C, G[C>G]C, G[C>A]C, and C[C>T]T, which correspond to translesion synthesis contexts associated with intrastrand crosslinks.^42^ Notably, IGF12 and IGF15 retained meaningful biological specificity, despite accounting for only 2.05% and 0.33% of the SBS variance respectively, and correlated as expected with held-out annotations (Fig. 4a,b; Extended Data Fig. 5c).

In summary, these 15 IGFs resolve the cross-class coordination and within-group variation which cannot be explained by isolated signatures and binary biomarkers. They are robust to biases from overall mutational burden and technical artefacts to identify specific DNA-repair, chromosomal-instability and mutagenic programmes.

### Continuous IGFs stratify clinical outcomes across treatment lines

To understand the clinical value of IGFs, we asked if the position of a tumour along these continuous axes explained differences in patient survival across successive lines of treatment. In contrast to clustering frameworks^20^ and supervised classifiers^21^ that force tumours into mutually exclusive groups or binary labels, continuous and near-orthogonal IGF scores enter directly into multivariable Cox proportional hazards models, preserving statistical power to resolve competing prognostic effects within individual tumours. We therefore screened all 15 IGFs in delayed-entry Cox models to test OS from diagnosis and progression-free survival from first– and second-line treatment initiation (PFS1 and PFS2), adjusted for major HGOC prognostic factors of age at diagnosis, FIGO stage, histotype and modality of primary surgery.

Higher TMEJ-associated IGF4 scores were significantly associated with lower mortality (OS HR per reference SD = 0.807, 95% CI 0.717–0.909; BH-adjusted q < 0.01; Fig. 4c) and first-line progression or death (PFS1 HR = 0.750, 0.668–0.843; q < 0.001). However, this association was attenuated for second-line therapy (PFS2 HR = 0.856, 0.750–0.978; q > 0.05). We also observed that the abortive-synthesis factor IGF11, which is also informed by TINS, showed a concordant protective OS trend before multiplicity correction. In contrast, the stalled-fork duplication factor IGF7 with short TD was associated with adverse OS and PFS1 (Fig. 4b,c). All four CIN factors had adverse effects for OS with nominal associations for IGF5, IGF8 and IGF9 and FDR-significant adverse hazards for IGF14, which characterizes sub-megabase deletions (Fig. 4c; Extended Data Fig. 6a–c).

These survival analyses showed that TMEJ-associated IGF4 was the primary protective determinant of first-line platinum response and overall survival. Stalled-fork duplication IGF7, chromosomal instability, and clock-like slippage IGFs had opposing effects and were associated with adverse risk. These data highlight the complexity of HGOC and that previous binary HRD classifiers could only group tumours into a single category using microhomology and cannot inform coincident opposing risks.

### Competing repair phenotypes resolve first-line outcomes beyond HRD

The GOG-0218 trial and a national cohort of first-line platinum-based treatment reported significantly differences in PFS1 between patients with *BRCA1*d and *BRCA2*d HGOC.^52,53^ We hypothesised that IGF4 and IGF7 scores could explain these differences as well as identifying other platinum-sensitive patients missed by established HRD biomarkers.

We first selected non-clear-cell HGOC patients with *BRCA1*, *BRCA2*, or CHORD-determined *BRCA*-type HRD to test the prognostic value of IGF4 and IGF7 for OS, PFS1, and PFS2. *BRCA1*d, *BRCA2*d and CHORD-determined *BRCA*-type HRD had lower 24-month OS hazards than HRP tumours (HR 0.28–0.42; all P < 0.01). However, only *BRCA2*d tumours maintained pronounced reductions in progression-or-death hazards across both first– and second-line treatment: median PFS1 was 76.5 months for *BRCA2*d tumours (95% CI 19.8–not estimable) compared with 20.4 months for *BRCA1*d tumours (95% CI 16.7–26.0; Extended Data Fig. 7a–c). We also observed that *TCRA*-derived T-cell fraction^29^ independently predicted lower OS and PFS1 hazards (HRs per 0.1 increase = 0.81 [95% CI 0.68–0.97] and 0.79 [95% CI 0.67–0.93]) in multivariable time-varying Cox models adjusted for clinical covariates. By contrast, other chromosomal architectures, ecDNA, breakage-fusion bridge and whole genome duplication, showed no independent PFS1 associations (Extended Data Fig. 7d).

We then compared the progression advantage of *BRCA2*d over *BRCA1*d, which persisted at 24 months for both PFS1 (HR = 0.41, 95% CI 0.21–0.82; P = 0.011) and PFS2 (HR = 0.22, 0.06–0.81; P = 0.023; OS remained less conclusive; Extended Data Fig. 7c). These results suggest that higher TMEJ-associated IGF4 activity in *BRCA2*d marks high intrinsic platinum sensitivity, whereas coexisting IGF4 and adverse IGF7 in *BRCA1*d provide a mechanistic basis for variable outcome in patients with non-*BRCA2* HRD. In addition, T-cell fraction, but not ecDNA (Extended Data Fig. 7d) or other architectural factors, is a strong independent predictor.

We then asked whether IGF4 could serve as a generalizable biomarker to identify all patients responding to platinum-based chemotherapy. We classified patients as IGF4-high or IGF4-low using the median IGF4 value and assessed the relationship with established binary HRDetect classification. In the 465-tumour HGOC cohort, 91 tumours (19.6%) were classified as IGF4-high/HRP, compared with only nine tumours showing the converse IGF4-low/HRD pattern (Fig. 5d,e). Most discordant IGF4-high/HRP tumours did not have an deleterious HRR-gene alteration (*N* = 70/91; 77%). However, patients with IGF4-high/HRP tumours achieved an unadjusted median PFS1 of 23.4 months (95% CI 20.1–32.7; 83 participants/54 events), closely approaching double-positive tumours at 24.4 months (20.5–35.6; 127/85) and substantially exceeding double-negative tumours at 16.6 months (13.9–19.9; 205/167; Fig. 5b). Corresponding unadjusted median OS values were 58.4, 73.0 and 39.1 months, respectively (Fig. 5a).

**Fig. 5.**
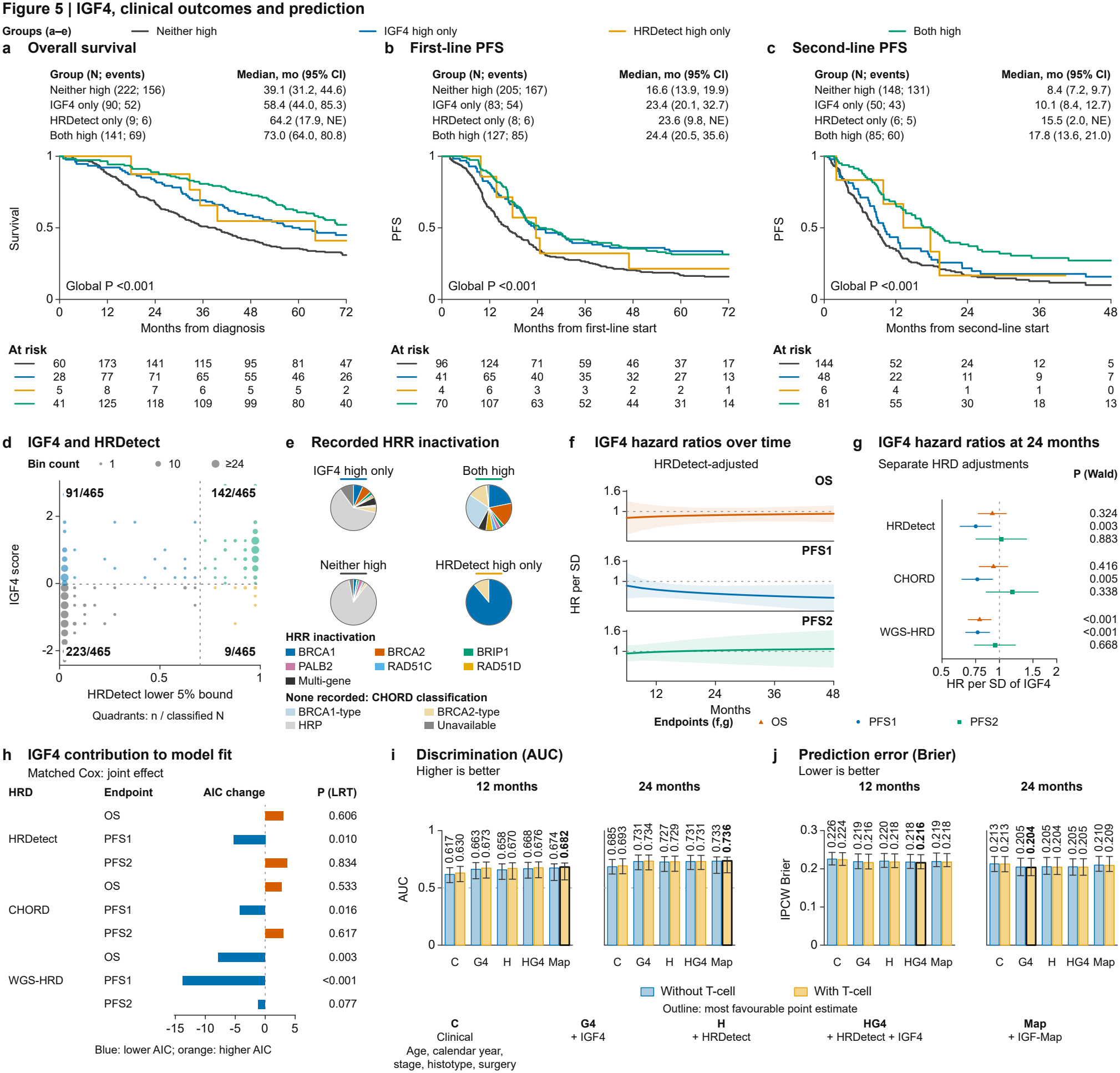
IGF4, clinical outcomes and post-platinum prediction. **a-c**, Unadjusted Kaplan-Meier overall survival (OS; diagnosis origin) and progression-free survival from first-line (PFS1) or second-line (PFS2) initiation. Participant/event totals are 462/283, 423/312 and 289/239. Delayed entry is retained; risk counts can therefore increase. Global *P* values are omnibus group-only Cox score tests. Medians have log-log 95% confidence intervals (CIs); NE, not estimable; NR, median not reached. The shared colour key in a–e identifies neither high, IGF4 high only, HRDetect high only and both high. **d,** Binned IGF4-HRDetect distribution in 465 reference tumours; symbol size increases with bin count and is capped for bins containing 24 or more tumours. High thresholds are the frozen IGF4 median (–0.0202) and HRDetect lower 5% bootstrap bound ≥0.7. Of 465 reference tumours, 91 were IGF4-high and HRDetect-negative, and nine were HRDetect-positive and IGF4-low. e, Recorded pathogenic homologous-recombination-repair gene inactivation within these groups; ‘None recorded’ denotes no recorded pathogenic inactivation and is subdivided by CHORD *BRCA1*-type, *BRCA2*-type, HR-proficient (HRP) or unavailable classification. f,g, IGF4 hazard ratios (HRs) per reference standard deviation over time after HRDetect adjustment (f), and at 24 months with separate HRD comparators (g). Models adjust for age, calendar year, stage, surgery and T-cell fraction, stratify by histotype, and include log-time interactions for IGF4, HRD and calendar year. OS/PFS1/PFS2 participant/event totals are 437/267, 400/295 and 277/227. Bands/bars are pointwise model-based 95% CIs; displayed *P* values are two-sided Wald tests. h, Full-minus-reduced Akaike information criterion and two-degree-of-freedom likelihood-ratio tests adding IGF4 and its time interaction to matched models. i,j, Repeated nested-cross-validated ridge Cox prediction of progression/death after first-line platinum completion (346 participants; 255 events): time-dependent area under the receiver operating characteristic curve (AUC; i) and inverse-probability-of-censoring-weighted Brier score (j). C includes age, calendar year, stage, histotype and surgery; G4/H/HG4/Map additionally include IGF4/HRDetect/both/the IGF-Map (all 15 IGFs), respectively, with or without T-cell fraction. Here, HRDetect denotes the supplied lower 5% bootstrap bound. Error bars show 95% percentile intervals from 1,000 participant pipeline bootstraps, conditional on the frozen representation. Outlines mark the most favourable point estimates (highest AUC or lowest Brier score), not significant differences. Without T-cell fraction, estimated 12-month AUC was 0.617 for the clinical model, 0.663 after adding IGF4 and 0.674 after adding all 15 IGFs. The corresponding 24-month AUCs were 0.685, 0.731 and 0.733. IGF, integrative genomic factor.

This prognostic advantage for first-line treatment persisted when we modelled continuous IGF4 score against all established HRD assays (HRDetect, CHORD and DRAGEN GIS). IGF4 had an HRD-independent protective value for response to first-line platinum-based treatment across all three histotype-stratified time-varying Cox models adjusted for age, calendar year, stage, surgery, and T-cell fraction (400 participants/295 events per model): 24-month PFS1 HRs per reference IGF4 SD were 0.751 for HRDetect (95% CI 0.622–0.907), 0.765 for CHORD (0.635–0.921), and 0.769 for DRAGEN GIS (0.665–0.889), with continuous IGF4 and its time-varying term significantly improving first-line PFS1 model fit beyond every HRD assay (likelihood-ratio P = 0.010, 0.016 and <0.001; all BH-corrected q < 0.05; Fig. 5f–h; Extended Data Fig. 9a,b). For OS, only the DRAGEN GIS model reached significance (joint q < 0.05). These results show that IGF4 identified 20% of patients missed by binary HRD classifications who experience prolonged first-line disease control with platinum-based treatment and a 19.3-month longer median overall survival. Although there was attenuated protective effect at PFS2, the data suggest that patients entering second-line therapy represent a population selected after escaping first-line disease control who may have other mechanisms of resistance,^15,54,55^ and prediction of OS by IGF4 was extremely robust.

### Genomic phenotypes inform post-platinum survival and PARPi benefit

We next evaluated whether IGF4 and the complete 15-factor IGF-Map predicted outcomes among patients who completed first-line platinum treatment and thus might inform the best choice between PARPi maintenance^4^ and surveillance. For this analysis, we selected 346 participants who were alive and progression-free at first-line platinum completion with specimens collected by that date (255 progression/death events). We used a repeated nested cross-validation (1,000 paired pipeline bootstraps) holding the genomic reference fixed to compare a baseline clinical ridge-Cox model of age, calendar year, FIGO stage, histotype and type of primary surgery against models adding IGF4, HRDetect, both, or all 15 IGFs, with and without T-cell fraction (Fig. 5i,j). We assessed added discrimination as the change in censoring-adjusted, time-dependent area under the receiver operating characteristic curve (ΔAUC) (Extended Data Fig. 9).

The addition of IGF4 to clinical parameters significantly improved 12– and 24-month post-platinum PFS prediction (*P* = 0.009 and *P* = 0.01), outperforming HRDetect alone (*P* = 0.022 and *P* = 0.029). In addition, IGF4 and IGF4-HRD models reduced 12-month Brier scores and improved discrimination (Extended Data Fig. 9c,d). The complete 15-factor IGF-Map achieved the highest point gains for prediction, but with wider uncertainty. These results indicate that IGF4 alone captured most of the immediate post-platinum PFS discrimination.

We additionally tested predictive value for longer 36-month overall survival^56^ from specimen collection using patient-held-out ridge-Cox models with nested penalty selection. The model including all 15 IGFs with clinical predictors significantly increased time-dependent AUC from 0.69 to 0.73 and reduced censoring-adjusted Brier error from 0.213 to 0.206 (Holm-adjusted P = 0.033 and 0.0065). Adding T-cell fraction to the model yielded only a marginal increase in AUC of 0.74 and a Brier score of 0.206 (Holm-adjusted P = 0.014 and 0.0020; Extended Data Fig. 10j–m). We used Uniform Manifold Approximation and Projection (UMAP) to assess the continuous gradient in predicted 36-month mortality risk across the IGF-Map (Extended Data Fig. 10d–f). The lowest risk was in the IGF4-high pole, followed by intermediate risk in the IGF7-high and IGF10-high territories, and the highest risk in the IGF3-high and CIN-enriched (IGF5/8/9) groups.

### Differential effects of IGF4 on PARP maintenance therapy

We then examined why baseline IGF4 predicted PFS1 but showed an attenuated effect in PFS2. During the recruitment period, PARPi maintenance entered routine NHS care primarily as second-line therapy after platinum-sensitive relapse (Table 1).^57^ and suggesting that IGF4 may interact with PARPi maintenance therapy. We observed strong survivorship selection from first-line therapy to second-line entry, with 71 of 210 patients with IGF4-high tumours remaining event-free during first-line therapy before censoring.

In agreement with survivorship selection, baseline after-index models showed higher PARPi treatment hazard ratios (smaller relative benefit) in relapsed IGF4-high than in relapsed IGF4-low disease, with a high-versus-low ratio of treatment HR of 2.13 in the shared biomarker cohort (95% CI 1.08–4.19; P = 0.029, BH-corrected q = 0.116; 195 participants/157 events) and 1.97 in the broader cohort (1.02–3.81; P = 0.045, q = 0.106). We observed the same directionality of interaction with less precision for IGF4 in time-varying models of PARPi similar to those interactions for PARPi and HRDetect, CHORD and DRAGEN GIS (Extended Fig. 11d,f,h,i).

To address potential biases and to identify true causal effects, we estimated the absolute treatment effects using causal inference and conducted a target-trial emulation via clone–censor–weighting to mimic a randomised controlled trial comparing PARPi initiation within 90 days of second-line platinum completion against no initiation through day 90.^58,59^ The studied population was 205 PARPi-naive participants (165 progression/death events; qualifying PARPi initiation within 90 days in 34/103 IGF4-low and 57/102 IGF4-high participants).

At the 12-month horizon, PARPi maintenance significantly reduced progression or risk of death in relapsed IGF4-low tumours by 23.8 percentage points (95% CI −38.6 to −9.0), compared with −9.1 points (−28.8 to 8.8) in relapsed IGF4-high tumours (low-minus-high difference −14.8 points, −37.7 to 10.3; strategy interaction HR ratio 1.21, 0.75–1.95, P = 0.425; Extended Data Fig. 11g,j). Thus, while high IGF4 marks exceptional first-line platinum durability, early-relapsing IGF4-high tumours show attenuated subsequent PARPi benefit whereas relapsed tumours with low baseline IGF4 that respond to second-line platinum derive substantial benefit from PARPi maintenance potential related to high sensitivity to prior platinum treatment. This pattern may reflect acquired resistance through *BRCA1/2* reversion deletions, some of which show junctional microhomology consistent with TMEJ.^15,54^

### A fixed reference transfers repair phenotypes across cohorts and cancers

To externally validate IGFs as tumour-agnostic biomarkers, we evaluated independent ovarian and pan-cancer cohorts against the locked 100KGP HGOC reference (Fig. 6a). First, we fitted independent de novo MOFA2 models to shared features (excluding TINS) in external ovarian cohorts from the Hartwig Medical Foundation (HMF;^60^ *N* = 147) and PCAWG^61^ (*N* = 66). Independent models in both cohorts reproduced both the TMEJ-associated (IGF4) and stalled-fork short-duplication (IGF7) loading patterns against the 100KGP reference, with joint loading cosines of 0.971 (95% feature-bootstrap CI 0.879–0.990) and 0.992 (0.980–0.998) in HMF, and 0.921 (0.831–0.971) and 0.989 (0.949–0.999) in PCAWG (Fig. 6b; Extended Data Fig. 12b,c).

**Fig. 6.**
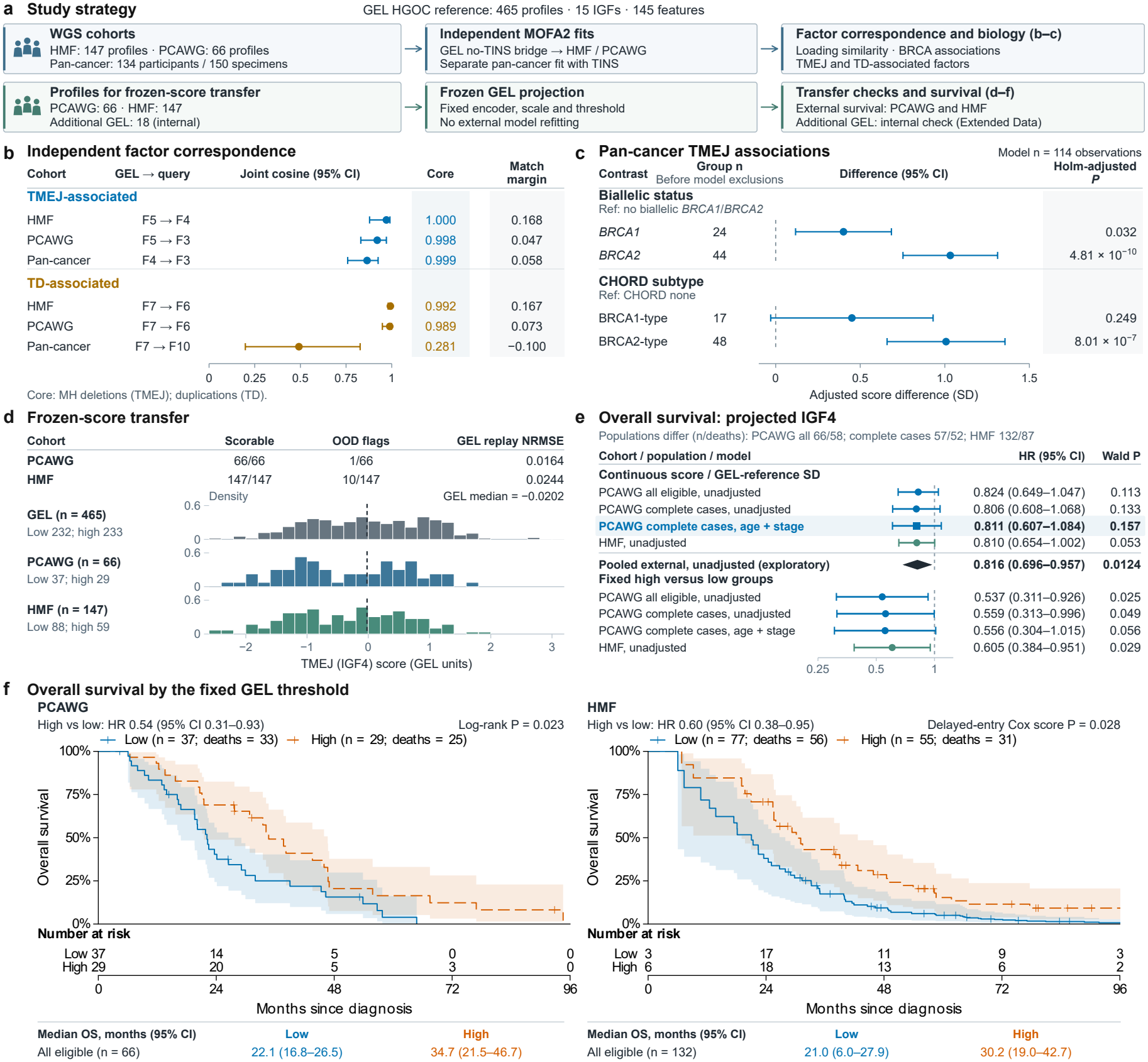
Independent factor correspondence, frozen projection and external survival. **a**, Independent MOFA2 fits assess loading correspondence; frozen projection applies the Genomics England (GEL) reference of 465 profiles, 15 integrative genomic factors (IGFs) and 145 features without refitting. The 18 additional GEL profiles provide an internal transfer check. b, Reference-weighted joint loading cosines and 95% feature-bootstrap intervals condition on fitted models. Core denotes microhomology-deletion (TMEJ) or duplication (TD) cosine; match margin subtracts the strongest alternative absolute similarity. Factor numbers are model-specific. HMF/PCAWG use no-TINS references; pan-cancer uses with-TINS references. Joint metrics exclude scalar TINS and use reference-specific active-view weights. TMEJ, theta-mediated end joining; TD, tandem duplication; TINS, templated insertions. c, Adjusted pan-cancer TMEJ-score differences with participant-clustered 95% confidence intervals (CIs). Models include 114 observations and adjust for tumour-type fixed effects, purity, tumour mutational burden and structural-variant burden; CHORD models additionally adjust for *BRCA* status. Units are pan-cancer score SDs calculated before model filtering. References are no biallelic *BRCA1/BRCA2* and CHORD none, respectively. Group counts 24/44 (*BRCA1/BRCA2*) and 17/48 (CHORD *BRCA1*-/*BRCA2*-type) precede model exclusions. Holm correction covers eight TMEJ/TD contrasts. These are separate reference comparisons, not a direct *BRCA2*-versus-*BRCA1* test or independent CHORD validation. **d,** Native GEL and projected PCAWG (66 profiles)/HMF (147 profiles) score distributions use GEL units, common 0.2-unit bins and within-cohort densities. The fixed GEL median (−0.0202; ties high) defines groups. We recovered the original IGF4 scores in 100KGP tumours rescored with the features available in PCAWG and HMF (normalised root-mean-square error 0.0164 and 0.0244, respectively). All 66 PCAWG and 147 HMF profiles were scorable. We retained the one PCAWG and ten HMF profiles flagged as outliers. Normalised root-mean-square error measures GEL replay error under query-feature masks relative to native GEL SD, not external accuracy. Out-of-distribution flags remain included. Unmeasured HMF TINS are not zeros. **e,** Diagnosis-origin OS Cox hazard ratios (HRs; 95% Wald CIs), per GEL-reference SD or high versus low. PCAWG all-eligible and nested complete-case models use 66/58 and 57/52 participants/deaths; HMF models are unadjusted (132/87). The shaded primary continuous PCAWG model adjusts for age and stage IV versus III. The diamond shows the exploratory pooled continuous estimate from unadjusted all-eligible PCAWG/HMF log-HRs and exported standard errors (common-effect inverse-variance weighting; 198 participants/145 deaths): HR 0.816 (95% CI 0.696–0.957), *P* = 0.0124. I² = 0% indicates no detected heterogeneity across two cohorts. Wald *P* values are two-sided and nominal (unadjusted for multiplicity); CIs condition on projected scores. HMF retains diagnosis-to-sampling delayed entry. **f,** Kaplan–Meier curves, 95% confidence bands, censoring ticks and risk counts for all-eligible PCAWG (66) and HMF (132). HRs compare high versus low; *P* values use PCAWG log-rank and HMF delayed-entry Cox score tests. Median OS by low/high group is descriptive; its 95% CIs invert log-log survival bands. Analyses retain full follow-up despite the 96-month display window. PCAWG, Pan-Cancer Analysis of Whole Genomes; HMF, Hartwig Medical Foundation; OS, overall survival.

Subsequently, we projected all 66 PCAWG profiles (including TINS) and 147 HMF profiles (excluding TINS) directly onto the locked 100KGP reference using a fixed Gaussian encoder. This approach assigns IGF scores to any new external tumour without retraining the MOFA2 model and maintains comparability with the 100KGP IGF-Map. All 15 factors met the numerical criteria for reference-replay in both cohorts. We primarily evaluated the projected IGF4 factor, for which the replay correlations were 0.9999 and 0.9997, the normalised root-mean-square errors were 0.016 and 0.024, and the nominal 95% conditional intervals covered 100% of the reference scores (with flags for values at the extremes of the reference distribution in 1/66 PCAWG profiles and 10/147 HMF profiles; Fig. 6d; Extended Data Fig. 12g). We converted the projected IGF4 scores into a binary variable using the discovery median from the 100KGP dataset (set at −0.0202; values equal to the threshold were classified as high), and categorised 29/66 PCAWG tumours and 59/147 HMF tumours as IGF4-high (Fig. 6d). We then used the binary IGF4 scores to assess their prognostic value in the two external ovarian cohorts. External tumours with high projected IGF4 replicated the protective effect observed in the 100KGP study for overall mortality. Unadjusted HRs for overall survival (OS) were 0.54 in the PCAWG cohort (95% CI 0.31–0.93; 66 participants/58 deaths; log-rank test P = 0.023) and 0.60 in the HMF cohort (0.38–0.95; 132/87; score-based test with delayed entry P = 0.028; 15 profiles lacked survival/entry data; Fig. 6f). We also observed a reproducible quantitative effect size between the discovery and validation cohorts. In the PCAWG cohort, the HR for OS (adjusted for age and stage) was 0.811 per SD of the 100KGP IGF reference value (0.607–1.084; 57 participants/52 deaths; binary IGF4-adjusted HR = 0.556, 95% CI 0.304–1.015). An exploratory common-effect meta-analysis of the all-eligible unadjusted PCAWG and HMF estimates, using inverse-variance weighting of log-HRs, yielded an HR of 0.816 per reference SD (95% CI 0.696–0.957; two-sided nominal P = 0.0124; 198 participants/145 deaths; Fig. 6e). No between-cohort heterogeneity was detected (I² = 0%), although only two external cohorts were available. This HR value aligns precisely with the estimate from the 100KGP discovery cohort (0.807) and the unadjusted continuous HR from the HMF cohort (0.810, 95% CI 0.654–1.002; disease stage unavailable; Fig. 6e).

To further assess performance of the MOFA model across time and multiple samples, we projected 18 additional tumour samples (11 spatial and 7 longitudinal) collected from 14 participants in the 100KGP HGOC reference group. Phenotypic distances within the same participant (calculated based on the 13 non-technical IGFs) were significantly smaller than those observed between participants with the same histotype (permutation *P* = 2.0 × 10⁻⁴; 13/14 evaluable; Extended Data Fig. 10c,g,h), highlighting the potential value of IGF-Map in tracking the evolution of individual samples along the IGF axes.

### IGF are independent of histotype in *BRCA1* and *BRCA2* cancers

Finally, we tested if the divergence between TMEJ and short TD was observed across all cancer types associated with pathogenic *BRCA1/2* variants and therefore invariant to cell of origin. We selected all non-HGOC participants carrying pathogenic variants in *BRCA1* or *BRCA2* identified in the cancer arm of the 100KGP project which comprised 134 participants (*N* = 150 tumour samples; *BRCA1* carriers with confirmed biallelic inactivation *N* = 24/44; *BRCA2* carriers with confirmed biallelic inactivation *N* = 44/88) distributed into seven main tumour groups (breast cancer, N = 64; gastrointestinal cancer including pancreatic and colorectal N = 20; lung and head and neck cancer N = 14; genitourinary cancer including prostate and renal N = 12; sarcoma N = 10; non-HGOC gynaecological cancers N = 9 and central nervous system tumours N = 5; Fig. 6a; Extended Data Fig. 12a). We used the same pipeline to analyse tumour–normal WGS, then fitted a de novo MOFA2 model for pan-cancer tumour features. The model identified a TMEJ factor (PAN-F3) with combined loadings that was highly correlated across all five categories of microhomology-mediated deletions (0.384–0.474, compared with 0.424–0.467 in the IGF4 model for HGOC) and a strong positive loading for TINS (+0.570; explaining 44.0% of TINS-view R²). This factor met the pre-established criteria for recovery compared with the IGF4 model for HGOC (joint loading cosine 0.865, 95% CI 0.759–0.925; two-factor subspace R² = 0.80). Furthermore, we identified other factors corresponding to the global mutational burden (PAN-F1; cosine 0.9997), megabase-scale chromosomal instability (CIN) (PAN-F4; 0.985), mismatch repair (MMR) deficiency (PAN-F2; 0.980), purity/technical factors (0.932), deamination/clock-like (PAN-F5; 0.930), and APOBEC activity (PAN-F15; 0.885) (also supported by correlations with MMR, clock-like, and APOBEC signatures with ρ = 0.266, 0.236, and 0.493, respectively; all with BH-corrected q-values < 0.05; Extended Data Fig. 12d,e).

Across the 150 specimens, PAN-F3 showed a strong correlation with the proportion of microhomology-mediated deletions (ρ = 0.714; q = 7.60 × 10⁻²³), SV5 (ρ = 0.692; q = 5.04 × 10⁻²¹), CHORD HRD probability (ρ = 0.726; q = 7.07 × 10⁻²⁴), and *BRCA2*-type probability (ρ = 0.748; q = 6.92 × 10⁻²⁶), as well as a more moderate correlation with the *BRCA1*-type probability (ρ = 0.371; q = 4.56 × 10⁻⁵; Extended Data Fig. 12e).

A key finding from the pan-cancer analysis was that, in unadjusted binary comparisons of genotypes, biallelic inactivation of the *BRCA2* gene was the only biallelic *BRCA1/2* category positively correlated with the TMEJ-associated PAN-F3 score (ρ = 0.502, P = 1.00 × 10⁻⁴, q = 0.0010 versus biallelic *BRCA1* ρ = −0.017, q = 0.906; monoallelic *BRCA1* ρ = −0.284, q = 0.0050; Extended Data Fig. 12e). In multivariable models adjusted for tumour group, purity, TMB, and SV load (N = 114 complete observations) using germline mutation carriers without biallelic *BRCA1/2* inactivation as the reference, TMEJ PAN-F3 scores were +1.032 SD higher in cases of biallelic *BRCA2* inactivation (95% CI: 0.753–1.312; P adjusted via the Holm method = 4.8 × 10⁻¹⁰; *N* = 44). This PAN-F3 elevation was >2.5-fold greater than the +0.401 SD increase observed in cases of biallelic *BRCA1* inactivation (0.118–0.684; *P* = 0.032; n = 24). Furthermore, when adjusting for the mutated *BRCA1/2* gene, an increase of +1.007 SD was observed in CHORD *BRCA2*-type tumours (0.659–1.356; *P* = 8.0 × 10⁻⁷; n = 48), compared with +0.451 SD in CHORD *BRCA1*-type tumours (−0.029 to 0.931; *P* = 0.25; n = 17; Fig. 6c).

These data demonstrate invariance with respect to the cell of origin and supports a model in which tumours with biallelic inactivation of the *BRCA1/2* genes utilise the TMEJ (microhomology-mediated DNA repair) mechanism, regardless of tissue of origin. In contrast, the complete HGOC IGF7 factor was not recovered as a unique axis of variation at the pan-cancer level (cosine 0.492, 0.199–0.827; two-factor subspace R² = 0.36; Fig. 6b; Extended Data Fig. 12b,c). We identified two pan-cancer candidate factors, PAN-F7 and PAN-F12, that replicated the pattern of 10–100 kb TDs observed in IGF7 (cosines 0.970 and 0.919; Extended Data Fig. 12c,d). Both PAN-F7 and PAN-F12 correlated with SV3 (ρ = 0.349 and 0.336; q < 0.001) and with biallelic *BRCA1* inactivation (ρ = 0.325, q = 0.0010, and ρ = 0.253, q = 0.0105, respectively). However, only PAN-F7, which showed inverse correlations with the biallelic loss of the *BRCA2* gene (ρ = −0.257, q = 0.0133) and with SV5 (ρ = −0.213, q = 0.0413), was associated with biallelic *TP53* inactivation (ρ = 0.299, q < 0.01, compared with ρ = −0.003, q = 0.987 for PAN-F12; Extended Data Fig. 12e). This suggests that *TP53* inactivation acts as a permissive mechanism for the emergence of small TDs in *BRCA1*d tumours. Taken together, this shows that across tumour types reliance on alternative repair via the TMEJ requires biallelic loss of the *BRCA1/2* genes and this occurs regardless of the cell of origin and is quantitatively dominated by *BRCA2* deficiency, whereas small TDs associated with *BRCA1* depend on the permissive inactivation of *TP53*.

## Discussion

The ability of binary biomarkers in precision oncology to explain divergent clinical outcomes among patients with the same HRD, MSI, or individual driver mutation labels has remained limited.^12,15,17^ Although mutational signatures have evolved from first-generation class-specific catalogues^1,2^ to second-generation supervised-learning classifiers^21,32^ or clustering of previously extracted signatures^24^, they have ignored biologically and clinically meaningful variance. Here, we linked clinically accredited WGS analyses with longitudinal national healthcare records for HGOC from 466 participants to establish a third-generation framework (IGF-Map). We leveraged this framework to identify 15 continuous, coexisting dimensions of cumulative genomic phenotypes derived from biologically informed products, which resolved three clinical challenges. First, we explained divergent outcomes between *BRCA1*d and *BRCA2*d tumours by showing that both share TMEJ (IGF4) usage, whereas *BRCA1*d tumours also use a distinct stalled-fork tandem duplication (IGF7) process. Second, we identified a significant subset of patients (91 of 465) classified as HRP by previous HRD classifiers who derived benefits from platinum-based therapy comparable to patients classified as TMEJ-high/HRD (Fig. 5a,b,d). Third, we developed an approach to project new tumours onto a fixed reference map learned from previous patients, enabling “*N* = 1” patient stratification and clinical trial design (Extended Data Fig. 12f,g).

A key determinant of HRD is the choice between alternative DNA repair mechanisms in the context of *BRCA1* or *BRCA2* deficiencies that shapes the architecture of the tumour genome and patient survival^8,9,26^. We found that, in both genotypes, the products of these repair processes were largely attributed to IGF4 and included TMEJ products such as microhomology deletions, non-repeat deletions, snap-back TINS, and kilobase-scale deletions and tandem duplications^18,43^. We observed a significantly stronger preference for TMEJ in biallelic *BRCA2*d than in *BRCA1*d cases, in both ovarian cancer cohorts (IGF4) and pan-cancer germline carriers (PAN-F3) (Fig. 6c; Extended Data Fig. 8c). Our findings indicate that *BRCA2*d, irrespective of cell of origin, preferentially repairs DSB via TMEJ, whereas *BRCA1*d also impairs upstream end resection and stalled-fork restart, generating 10–100-kb tandem duplications that oppose TINS and microhomology deletions (IGF7 and PAN-F7)^9,26^. This difference in repair choice may explain nearly fourfold longer first-line progression-free survival observed in *BRCA2*d ovarian cancers. Although both IGF4 (productive TMEJ) and IGF11 (microhomology-independent abortive TINS synthesis with small blunt deletions and short inversions) were correlated with platinum sensitivity, we also found that separating composite IGF4, IGF7 and IGF11 profiles clarifies favourable survival in HRP ovarian cancers and motivates their evaluation in trials of Pol θ inhibitors^25,26^ and longitudinal clonal decomposition studies^62^.

We found that factors associated with DNA repair (IGF4 and IGF7) were negatively correlated with ploidy, whole-genome doubling (WGD), and breakage–fusion–bridge (BFB) cycles, in contrast to the three CIN factors (IGF5, IGF8, and IGF9), which were associated with high ploidy, WGD, and amplification of the *CCNE1* gene (located in the proximal 19q12 region) (Fig. 4b). These opposing associations with ploidy in HGOC support the mechanistic hypothesis that WGD buffers against the lethal loss of genes during large-scale chromosomal restructuring,^63^ whereas TMEJ processes and the repair of stalled replication forks resolve breaks locally without tetraploidisation. This process could also explain the observed excess of whole-chromosome losses relative to gains, as revealed by our copy-number driver analysis and supported by similar findings in micronucleation models of CIN.^64^ Our results mirror earlier observations of distinct structural routes to *CCNE1* amplification, and we provide evidence that proximal *CCNE1* amplification is driven by ecDNA and coordinated megabase rearrangements aligned with Pol θ-mediated circularisation and maintenance of ecDNA amplicons^47^ (IGF5), tandem-duplication-driven size restructuring (IGF8)^44^, or BFB cycles (IGF9)^45,46^. Amplification of *AKT2* on distal 19q13.2 was associated exclusively with IGF9, reflecting progressive chromosome-arm bridge-breakage cycles that sweep across chromosome 19q to co-amplify distal *AKT2* alongside proximal *CCNE1*. The fourth CIN factor (IGF14) captured fragile-site deletion erosion associated with replication stress and independently predicted worse overall survival. Signatures of mutagenic processes in clear-cell and endometrioid cancers include MMRd in IGF2, mitotic deamination and slippage in IGF3, fork-coupled APOBEC activity in IGF12^41,49^, and oxidative damage in IGF10^39,65^. Although these processes share overlapping products, their distinct biological and clinical meaning depends on the context in which they occur.

These continuous phenotypes have clinical impact and predict better response to platinum-based chemotherapy. IGF4 outperformed binary HRD assays as the primary genomic predictor of first-line platinum durability, rescuing 19.6% of reference tumours missed by HRDetect with nearly 20 months longer median overall survival (Fig. 5a,d). We found that IGF4 had the highest discriminatory value for 12– and 24-month post-platinum PFS prediction, whereas all IGFs and the T-cell fraction were required for the most accurate 36-month OS prediction. The tumour-agnostic implication of the HGOC results is suggested by the longer PFS observed in germline *BRCA2* versus *BRCA1* carriers in cisplatin-treated pancreatic cancer (11.3 versus 6.8 months)^11^.

Our study has limitations. For example, our approach focused on identifying cumulative genomic footprints from baseline tumour genomes, whereas biomarker interpretation in relapsed disease must account for selective evolutionary filtering across prior treatment lines which may strongly alter the study population. In a target-trial emulation of second-line PARPi maintenance, initiation within 90 days of platinum completion reduced the risk of progression or death at 12 months by 23.8 percentage points in relapsed platinum-responsive IGF4-low tumours, whereas risk reductions were attenuated in early-relapsing IGF4-high disease. Several known mechanisms of acquired therapy resistance involve secondary restoration of homologous recombination or non-genetic adaptations under platinum selection, and we speculate that the filtered subset of IGF4-high tumours entering second-line therapy might be driven by such acquired resistance processes after escaping initial platinum control. In support of this hypothesis, recent studies found that microhomology-mediated *BRCA1* and *BRCA2* reversion mutations^15,54^ and replication-fork stabilisation^55^ could restore repair proficiency and promote clinical resistance to platinum and PARPi therapy. However, our study cannot inform mechanistic interpretation of these data.

Together, our findings highlight that the complex nature of repair, mutagenic and structural processes, which involve multiple types of genomic alterations (SNVs, indels, TINS, CNAs, SVs and ecDNA), requires a comprehensive multiview integrative approach for accurate identification of all biologically meaningful variation. We provide evidence that such an approach is essential for deciphering the processes shaping both ovarian and most other *BRCA1/2*-deficient cancers and for identifying patients at risk of aggressive relapse. Looking ahead, our study supports embedding routine clinical WGS and fixed-reference scoring within national learning healthcare systems^27,66^ to enable direct comparison of incoming patients with historical cohorts, inform patient-specific digital twins^67^, and drive the development of tumour-agnostic predictive biomarkers for targeted therapy trials (Extended Data Fig. 12f).

## Methods

### HGOC cohort, WGS and variant calling

#### Cohort and clinical records

We used data donated by participants enrolled in Genomics England’s 100,000 Genomes Project (100KGP)^27^ with written informed consent (REC 14/EE/1112), deposited in and accessed from the National Genomic Research Library (NGRL)^31^ under research project code RR954. We extracted data from anonymised electronic healthcare records (EHRs) of a subgroup of patients enrolled in the CTCROV04 study (REC 07/Q0106/63). We integrated data from case report forms (CRFs) with hospital episode statistics, data from the National Cancer Registration and Analysis Service (NCRAS), systemic anti-cancer therapy (SACT) records, imaging reports, mortality registries, and diagnostic histopathology descriptions.

We used ovarian cancer ICD-10 codes and identified 662 patients from the 14,362 participants sequenced as part of the NGRL oncology program. We constructed clinical histories for each participant by chronologically integrating data on diagnosis, treatment, and death. We applied an automated algorithm to confirm that the primary tumour originated in the ovaries or fallopian tubes in 623 cases (excluding 39 cases where the primary tumour was located elsewhere). We applied a natural language processing (NLP) algorithm to extract histological descriptors from pathology reports available for 532 participants. We verified these descriptors by cross-referencing them with ICD-O-3 morphology codes and the original case report forms (CRFs). When we identified discrepancies or missing data, we manually reviewed them using the OpenRefine platform. This process yielded a final cohort of 466 participants with high-grade ovarian carcinoma (HGOC). The 484 samples (tumour tissue and normal tissue) obtained from these 466 participants yielded 466 participant-level “OncoPrint” representations, 483 eligible mutational signature profiles, and 465 complete reference profiles. Details regarding clinical processing and rules concerning sample context are presented in Supplementary Methods.

### Whole-genome sequencing

Clinical sequencing predominantly used PCR-free, 150-bp paired-end Illumina libraries. The cancer pipeline used GRCh38+Decoy+HLA and DRAGEN v4.0.5; Strelka v2.9.9^68^ called somatic single-nucleotide variants (SNVs) and insertions/deletions (indels) <50 bp; Manta v1.5^69^ called structural variants (SVs) and indels ≥50 bp. DRAGEN supplied germline variants, copy-number variants, purity and ploidy^70^; Ccube provided an additional purity estimate.^71^ Library inputs, coverage, filtering and annotation are specified in Supplementary Methods.

### Derivation of genomic features

#### Gene status and driver discovery

We used the ACMG–AMP and ClinGen/CGC/VICC guidelines to annotate variants in genes with known mechanisms of action, as per the OncoKB database.^72,73,74,75^ To define amplifications, we used the criterion: copy number > 2 × ploidy + 1. Germline pathogenicity and somatic oncogenicity were assessed separately. We annotated oncogene for activation, fusion and amplification, and tumour-suppressor/dual-function genes for partial inactivation from homozygous deletion. Separately, we annotated *BRCA1*, *BRCA2* and *TP53* for the pan-cancer analyses as monoallelic, biallelic and unresolved categories losses. Variant-level rules are presented in Supplementary Methods.

We tested mutual exclusivity and co-occurrence using Rediscover method. We separated binary gene-by-specimen matrices for HGSC and OCCC and accounted for gene– and specimen-specific alteration frequencies.^76^ We used BH correction^77^ to jointly cover both directions for all unordered gene pairs within each histotype.

We used GISTIC2 to identify recurrent copy-number regions at q <0.05 in the original 400-specimen HGSC population.^78^ We summarised autosomal gain/loss lengths and gene content after collapsing repeated interval annotations in a separate participant-level analysis. Each participant contributed with equal weight to the summaries and were resampled with their intervals together. We used paired Wilcoxon tests to compare median log10 lengths and multigene-interval fractions, with BH correction across these two tests.

### HRD, mutational burden and chromosomal architecture metrics

We used three methods to assess HRD status. HRDetect positivity was defined based on a probability ≥0.7.^21^ CHORD HRD/HRP and *BRCA1*-/*BRCA2*-type calls were defined using published thresholds without re-estimation, retaining indeterminate calls as unclassified.^32^ We defined HRD based on DRAGEN genomic instability score (GIS) at score ≥ 42.

To determine tumour mutational burden (TMB), we divided the number of small, high-confidence, non-synonymous somatic variants by the length of the analyzable coding sequence (in megabases). We calculated the weighted genome-instability index (wGII) as defined previously.^79^ We defined whole-genome doubling (WGD) as the estimated total copy number ≥3 present in >50% of retained autosomal sequence. For a sensitivity analysis, we define WGDS as ploidy >2.7.

We used published AmpliconArchitect/AmpliconClassifier annotations to define extrachromosomal DNA (ecDNA), breakage–fusion–bridge (BFB) and other focal-amplification architectures.^80^ We used published WGS-derived T-cell fractions based on the V(D)J-associated deletion at *TCRA/TRD*.^29^ All definitions are detailed in Supplementary Methods.

### Signature extraction and assignment

We used SigProfilerMatrixGenerator to produce SBS96, DBS78, ID83, SV32 and CN48 matrices. SigProfilerExtractor contributions were annotated against COSMIC v3.4. ^1,81,82^ We adapted the previous low-pass WGS copy-number profiles to extract CX signatures.^2^ We converted fractions without renormalisation to percentage exposures.

### Variation in mutational signatures

#### Signature visualisation

For the annotated heatmap, we defined prevalence as the proportion of measured tumours with fitted exposure >0, excluding missing measurements and including measured zeroes in the denominator. For each of the SBS, DBS, ID, SV, CN and CX signature families, we ranked prevalence within each family, resolving ties alphabetically, and retained the ten most prevalent signatures. In addition, we included the available SBS2, SBS3, SBS13, SBS18, SBS31, SBS35, SBS36, SBS44, ID6, ID8, SV3, SV5, CN17 and CX3 signatures. Exposures were log(1 + exposure)-transformed and standardised within each signature across measured tumours. Colour values were clipped at ±2.5, with measured zeroes and missing values shown separately.

### Footprint comparisons and networks

We selected one specimen per participant using fresh-frozen preparation, higher purity, PCR-free library and ascending specimen identifier. For group comparisons, we used median differences, Cliff’s delta, two-sided Wilcoxon tests and participant-bootstrap intervals. We quantified variation remaining within labels as within-group divided by total exposure sums of squares as a descriptive measure of exposure variation. All estimable values were corrected using the Benjamini–Hochberg (BH) method. Additional details about comparison families, estimands and resampling procedure are provided in Supplementary Methods.

To test correlations between mutation signatures, we used cross-family Kendall τb tests, which required ≥10 complete profiles, ≥3 positive exposures per signature and non-constant values. All estimable pairs were BH-corrected. For mutational signature network analyses, we retained associations with q < 0.05 and |τb| ≥ 0.10. Positive associations formed a τb-weighted graph using the union of each signature’s twelve strongest eligible edges. We performed Leiden modularity clustering over 100 iterations.^83^ We evaluated node presence, edge retention, and community coassignment across 100 participant-bootstrap networks, including graph-parameter sensitivity analyses.

### Learning integrative genomic factors (IGFs)

#### Features extraction

We derived count-based mutational products using the CHORD^32^ framework and templated insertions (TINS)^19^ by aligning inserted sequences and their reverse complements to 50-bp reference flanks, allowing a ±1-bp tolerance at match boundaries (detailed in the Supplementary Methods).

We organised the 145 features into 11 views: SBS96; six five-feature indel views, separating insertions and deletions by repeat, microhomology, or neither context; three six-feature SV views for deletions, tandem duplications, and inversions; and one TINS count. Microhomology channels were stratified by microhomology length. Other indel and SV channels were stratified by event length. The feature dictionary is provided in the Supplementary Methods.

### Model selection and stability

We applied multiview Bayesian group factor analysis (MOFA2)^30^ to infer continuous sample factor scores shared across views. We used a structured grid of 108 models that evaluated four feature-view configurations (SBS + indel; SBS + indel + SV; SBS + indel + SV + TINS; and + binary driver views), three count transformations (raw unstandardised counts, square-root-standardised counts, and log(1 + count)-standardised counts), three factor dimensions (10, 12 or 15 factors) and three random initialisation seeds (64, 128 or 256).

We selected the models with an absolute Pearson correlation below 0.50 between factor scores. We then followed two unsupervised criteria to select the winning model. First a non-redundancy criterion defined as a maximum pairwise absolute factor-score correlation of |r| < 0.50. The second criterion was defined as the highest mean variance reconstruction (R²) across four structural and repair target views and weighting each view equally: SV deletions, SV duplications, SV inversions, and TINS (detailed in the Supplementary Methods).

We evaluated factor reproducibility across random seeds, across 10-, 12– and 15-factor solutions, and between log(1 + count)– and square-root-standardised models. We assessed reproducibility of the factors across model fits using the Hungarian bipartite matching on absolute shared-sample score correlations (detailed in the Supplementary Methods).

### Factor interpretation and annotation

We interpreted each of the 15 integrative genomic factors (IGFs) based on the signed feature weights, view-specific variance explained (R²). Further internal validity was tested using the statistical associations with held-out biological, clinical and technical annotations. Associations with continuous annotations were tested using two-sided Spearman rank correlations, while binary annotations were evaluated using signed Spearman correlations with P-values derived from 9,999 label permutations and Phipson–Smyth add-one correction^84^. BH FDR correction was applied across the prespecified family of 945 annotation tests.^77^

### Clinical outcomes and treatment response prediction

#### Clinical data and endpoints

We integrated curated systemic anti-cancer therapy (SACT) administration records to curated clinical histories across individual participants. To define progression dates, we selected the qualifying CT/MRI scan closest to the date recorded in the SACT records for the decision to initiate the next line of treatment (SACT Decision-to-Treat date). We then calculated the interval between the decision date and the later of the following two time points: completion of the prior treatment or 90 days before the decision to initiate the next line of therapy. When no qualifying imaging studies were identified, we used the decision date as the treatment date. We validated these real-world progression criteria against RECIST assessments of radiological studies and GCIG CA-125 analysis^85^ in 44 participants from the CTCROV04 study.

We defined clinical platinum sensitivity by calculating the treatment-free duration from the final platinum dose to documented progression or death. We categorised durations ≥6 months as platinum-sensitive and <6 months as platinum-resistant. Long-term survival (LTS) was defined as overall survival of 5 years or more from initial diagnosis. Short-term survival (STS) was defined as overall survival of less than 1 year.

The primary clinical endpoints of the study included overall survival (OS), first-line progression-free survival (PFS1), and second-line progression-free survival (PFS2). We measured OS from initial histological diagnosis to death from any cause. We measure PFS1 and PFS2 from first– and second-line therapy initiation to second progression or death. The administrative follow-up date of the study was on 31 January 2024. We evaluated follow-up maturity using reverse Kaplan–Meier median estimates and Clark’s completeness index^86^ (detailed in Supplementary Methods).

### Prognostic associations of IGFs

Two-sided Cox proportional hazard models (function coxph from the survival R package) were used for survival analysis for each IGF across OS, PFS1, and PFS2.^87^ Cox proportional hazard models were adjusted for age group (<65 versus ≥65 years), FIGO stage (I/II versus III/IV), histotype (HGSC versus non-HGSC), and primary surgical modality. Secondary sensitivity models were additionally corrected for ECOG performance status, continuous T-cell fraction, or both. We calculated hazard ratios scaled per 1 standard deviation (SD) of the 465-tumour 100KGP reference distribution. Two-sided Wald test was used to evaluate statistical significance and 95% confidence intervals of regression coefficients obtained from Cox proportional hazard models. P values were corrected for multiple testing across 15 factor hypotheses using the Benjamini–Hochberg (BH) false-discovery-rate method.^77^ Benjamini–Yekutieli sensitivity checks tested dependence across hypothesis families.^88^ Proportional-hazards assumptions were tested using scaled Schoenfeld residual tests (cox.zph).^89^ Time-varying Cox models with factor-by-log(time) interaction terms were tested in sensitivity analysis (detailed in Supplementary Methods).

### Survival across ***BRCA1/2*** and CHORD groups

We benchmark the survival analysis against established molecular subgroups in non-clear cell HGOC. Kaplan–Meier estimates (function survfit from the survival R package) and two-sided Cox proportional hazard models were used for survival analysis for patients with recorded *BRCA1* inactivation, *BRCA2* inactivation, CHORD-only *BRCA1*-type or *BRCA2*-type HRD, and HR proficiency without recorded *BRCA1/2* inactivation. Dual-positive and unclassified cases were excluded. Time-varying Cox models of molecular-group-by-log(time) and calendar-year-by-log(time) interaction terms were corrected for age at diagnosis, baseline FIGO stage, and primary surgical modality. We used the calendar year to account for differences in treatment era and ascertainment. Cox models were tested in a secondary analysis of matched complete-case models to evaluate baseline clinical covariates alone, clinical variables plus continuous T-cell fraction, and a full model plus T-cell fraction, ecDNA, BFB, and WGD. Group HRs at 24 months were estimated using the full coefficient covariance (detailed in Supplementary Methods).

### Molecular groups and IGF4 beyond HRD

Nested time-varying cox proportional hazard models were used to evaluate independent IGF4 added prognostic information beyond HRDetect, CHORD probability or DRAGEN GIS. Separate models for each HRD measure and endpoint were stratified by histotype and corrected for age per 10 years, calendar year per 5 years, stage, primary surgical modality and T-cell fraction. All Cox proportional hazard models included HRD-by-log-time and calendar-year-by-log-time terms. Expanded models jointly added the main effect of IGF4 and its time-varying interaction IGF4 × log(t / 365.25). Two-degree-of-freedom likelihood-ratio test (with BH FDR correction across comparators) was used to assess statistical significance for the added value of IGF4 versus HRD assays. Kaplan–Meier estimates were calculated for four molecular groups stratified using locked thresholds: IGF4 ≥ −0.0201574116945267 (reported as −0.0202; the 465-tumour reference median) and HRDetect lower fifth-percentile bootstrap probability ≥ 0.70 (detailed in Supplementary Methods).

### Prediction after first-line platinum

We designed a landmark analysis at first-line platinum completion to predict progression or death within 12 and 24 months. Eligibility criteria for the analysis were as follows: participants had to be alive and progression-free, have their representative specimen collected by that date, and have no PARPi initiation on or before that date. A ridge-penalised Cox model was used to limit coefficient instability. Multiple modelling strategies were used to compare the predictive value of IGF4 and HRD assays: 1. Clinical model of age at diagnosis, calendar year, stage, histotype and primary surgical modality; 2. Clinical model plus IGF4; 3. Clinical model plus one HRD measure; 4. Clinical model plus IGF4 plus that HRD measure; and 5. Clinical model plus all 15 IGFs. Each model also had a counterpart adding T-cell fraction. We estimated predictive performance using nested cross-validation, with three repetitions of five-fold outer cross-validation. Models were trained on 80% of the data and evaluated on the held-out 20%. Within each training loop, the L2 penalty was tuned to minimise mean 12– and 24-month inverse-probability-of-censoring-weighted (IPCW) Brier error.^90^ We quantified the time-dependent area under the receiver operating characteristic curve (AUC)^91^, Brier error and calibration with 95% confidence intervals for paired model differences derived from 1,000 participant-level bootstrap replicates. ΔAUC was calculated as the difference between the augmented-model and clinical-model AUCs. Factor definitions and prior selection of IGF4 were held fixed (detailed in Supplementary Methods).

### Overall-survival prediction

We separately assessed the value of IGFs to predict survival at 36 months after specimen collection. Ridge-penalised Cox models were trained using age, FIGO stage, histotype, ECOG performance status, residual disease and surgical modality across five outer and three inner cross-validation folds. Patient-held-out Cox predictions were tuned using one-standard-error partial-likelihood rule. Paired differences in 36-month time-dependent AUC and censoring-adjusted Brier score between clinical-only models and models adding all 15 IGFs (with and without T-cell fraction) were evaluated across 2,000 paired bootstrap replicates of the held-out linear predictors with Holm multiplicity correction^92^ (detailed in Supplementary Methods).

### Second-line PARP-inhibitor maintenance trial emulation

We emulated a phase III randomised controlled biomarker trial of second-line platinum chemotherapy followed by PARPi maintenance within 0–90 days after completion of second-line platinum chemotherapy and before progression or death, or no maintenance.^58^ Trial eligibility criteria were as follows: 1. no prior PARPi exposure; 2. non-clear-cell histology; 3. completion of second-line platinum chemotherapy; and 4. a WGS-evaluable tumour specimen collected on or before completion of platinum chemotherapy. Start–stop Cox proportional hazards models with time-varying PARPi exposure and participant-clustered robust standard errors evaluated treatment-by-biomarker interactions in four binary biomarker strata (IGF4, HRDetect, DRAGEN GIS, and CHORD). Multivariable Cox proportional hazards models of biomarker interactions were adjusted for baseline clinical variables, including age at diagnosis, index calendar year, prior platinum-free interval, FIGO stage, primary surgical modality, histotype, baseline ECOG performance status, and systemic chemotherapy regimen. Statistical evaluations were performed across the full cohort of 205 participants as well as a four-marker complete-case subset of 195 participants.

We used a clone–censor–weight approach^59^ to estimate absolute risk differences between the two maintenance strategies. At baseline, each participant was duplicated into both treatment arms and artificially censored upon protocol deviation. Time-updated inverse-probability-of-censoring weights were estimated from daily initiation hazards. Weighted Kaplan–Meier estimators calculated the 12-month risks of progression or death and the corresponding risk differences within and between biomarker strata. We obtained 95% confidence intervals from 1,000 participant-bootstrap replicates (detailed in Supplementary Methods).

### External validation and projection

#### External cohorts and harmonisation

We downloaded harmonised CHORD feature matrices for external ovarian cancer WGS cohorts from the supplementary data of Nguyen et al.^32^, comprising 147 Hartwig Medical Foundation (HMF)^60^ and 66 Pan-Cancer Analysis of Whole Genomes (PCAWG)^61^ profiles. For PCAWG, we linked TINS features and complementary genomic biomarker data from Moore et al.^19^. For the HMF cohort, TINS were not derived. Clinical and survival data were obtained from de Witte et al.^93^ for HMF and downloaded for PCAWG from the ICGC 25K open-access repository (s3://icgc25k-open/, accessed via the AWS CLI at https://object.genomeinformatics.org). We used two external validation strategies. We first trained de novo MOFA2 models on shared feature views (excluding TINS). We then applied fixed-reference projections to all available reference features per cohort (including TINS in PCAWG and excluding TINS in HMF).

In addition, we assembled a non-overlapping 100KGP pan-cancer germline *BRCA1/BRCA2* carrier cohort. We selected all patients with germline *BRCA1/2* variants reported by Sosinsky et al.^27^, which identified 134 participants and 150 tumour specimens across seven cancer groups (breast, gastrointestinal, lung and head and neck, genitourinary, sarcoma, non-HGOC gynaecological and central nervous system). We processed the tumour–normal WGS data using our clinically validated pipeline and extracted all 145 mutational features using the same method as described above for the 100KGP HGOC discovery cohort.

### Independent factor recovery

We matched the de novo MOFA2 models trained for the HMF and PCAWG ovarian cohorts against a GEL HGOC reference model trained on the same SBS, indel and SV views (excluding TINS). We trained de novo MOFA2 models for the pan-cancer cohort and matched it against the full 145-feature GEL reference model. We aligned factor loading matrices using optimal one-to-one Hungarian assignment with sign alignment. Factor alignment was evaluated using reference-weighted joint cosine similarity across active views. Prespecified recovery criteria were based on similarity thresholds, separation from alternative matches and consistency of mechanism-associated features. We tested the recovery of each reference factor as a single-factor recovery, a two-factor split or unmatched. We estimated confidence intervals for factor similarity using non-parametric feature bootstrapping and tested whether observed similarity exceeded that expected under random feature-label permutations. We used 100 bootstrap replicates and 100 permutations for the ovarian cohorts, and 2,000 bootstrap replicates and 2,000 permutations for the pan-cancer cohort (detailed in Supplementary Methods).

### Pan-cancer genetic associations

We used linear regression models to evaluate associations between *BRCA1/BRCA2*/CHORD *BRCA*-type groups and standardised pan-cancer IGF scores. The models were adjusted for tumour-group fixed effects, participant-clustered standard errors, sample purity, log-transformed SBS load and log-transformed SV load. Holm–Bonferroni correction was applied across all eight planned comparisons. We then calculated Spearman rank correlation coefficients for 330 factor–feature combinations. Benjamini-Hochberg correction was applied to all correlations (detailed in Supplementary Methods).

### Frozen-encoder latent projection into the 100KGP reference

We developed a frozen Gaussian encoder to project new tumours into the 15-factor 100KGP reference without refitting MOFA2. Three inputs are required for the projection method: 1. the locked reference model parameters; 2. the feature-availability pattern of the query dataset; and 3. feature counts from the query tumours as per 100KGP model definitions. Feature counts derived from query profiles were aligned with 100KGP feature definitions, log1p-transformed, and standardised using the saved reference means and standard deviations. We used the frozen Gaussian encoder to estimate all 15 factor scores jointly. If a feature was unavailable in a query dataset, it was omitted from the likelihood computation and not recorded as zero. We applied an affine calibration to map the calculated factor scores to the original 100KGP coordinates. We held out one of five folds at a time to assess score recovery. We chose the ridge penalty by five-fold cross-validation in the remaining reference tumours. The selected penalty for the final fit was zero, and we therefore fitted the calibration by ordinary least squares using all 465 reference tumours. Score recovery was evaluated based on rescoring reference tumours under each external feature-availability pattern. We assessed the compatibility of external profiles with the reference using reconstruction errors, distances in factor-score space and the proportion of features with extreme values relative to reference tumours scored under the same feature-availability pattern (Supplementary Methods).

### Projection of matched spatial and temporal samples

The HGOC cohort included 14 participants with 18 additional spatial (n = 11) or temporal (n = 7) specimens. We selected samples excluded from the IGF-Map and tested the similarity of IGFs between specimens from the same participant and specimens from other participants with the same histotype. We scored the reference and additional specimens with the locked Gaussian encoder using all 145 features. Euclidean distances were calculated across 13 factors, excluding IGF2 and IGF6, after scaling each factor by its 100KGP reference standard deviation. For each additional specimen, we calculated its distance to the participant’s own reference specimen and the median distance to reference specimens from other participants with the same histotype. We averaged these differences first within participants and then across the 13 evaluable participants. We used a two-sided permutation test to reassign reference specimens among paired participants within each histotype, while keeping each participant’s additional specimens together (detailed in Supplementary Methods).

### External survival analysis

Kaplan–Meier estimates and two-sided Cox proportional hazard models were used for survival analysis across subgroups. We matched projected IGF4 scores to survival records by specimen identifier, using one profile per participant. All 66 PCAWG participants (58 deaths) and 132 of 147 HMF participants (87 deaths) had evaluable records. All PCAWG participants entered the risk set at diagnosis. In HMF, 123 of 132 participants entered at specimen collection after diagnosis. Univariable Cox proportional hazards models validated the prognostic value of both continuous IGF4 score per 100KGP reference standard deviation and the binary IGF4 score defined by the 100KGP median (−0.0202). Cox models were corrected for age at diagnosis and FIGO stage for the PCAWG cohort. We compared survival between IGF4 groups using a two-sided log-rank test in PCAWG and a two-sided Cox score test accounting for delayed entry in HMF. In a post-hoc analysis, we combined the unadjusted log hazard ratios for continuous IGF4 from the two cohorts using inverse-variance weighting under a common-effect model. We assessed heterogeneity using Cochran’s Q and I² (detailed in Supplementary Methods).

## Data availability

Individual-level Genomics England data are available to approved researchers via the secure National Genomic Research Library.^31^

## Code availability

The analysis code used in this study will be available to approved researchers within the Genomics England Trusted Research Environment (TRE) at /published_data_archive/paper_data/paper_data_RR954, subject to its access requirements.

## Acknowledgements

We gratefully acknowledge the participants of the National Genomic Research Library (NGRL), whose contributions made this research possible. Secure access to the NGRL under project ID **RR954** was provided by Genomics England, which delivers the NGRL in partnership with NHS England, and is wholly owned by the UK Department of Health and Social Care. The NGRL contains participants’ health data collected by the NHS as part of their care, along with samples and data from their participation in research, for which fully informed consent has been obtained. This includes genomic and clinical data provided through the NHS Genomic Medicine Service, as well as data obtained through research studies, including the 100,000 Genomes Project and the Generation Study, both of which are delivered in partnership with the NHS, and from other research cohorts involving external collaborators. We thank the Bioinformatics Core Facility at the Cancer Research UK Cambridge Institute for statistical support.

## Author contributions

**Conceptualization:** IGF (lead), JDB (supporting)

**Methodology:** IGF, LP, HA, MT, FM, MCO, JA, AS, JDB

**Formal analysis:** IGF, JA, AS

**Data curation and resources:** IGF, JA, AS, PT, PS

**Visualization:** IGF

**Funding acquisition:** IGF, JDB

**Project administration:** IGF

**Supervision:** JDB

**Writing – original draft:** IGF

**Writing – review & editing:** all authors

IGF performed all additional analyses, interpreted the resulting data, and prepared the revised manuscript and response to reviewers. JDB provided feedback on the revisions.

## Extended Data figure captions

**Extended Data Fig. 1.**
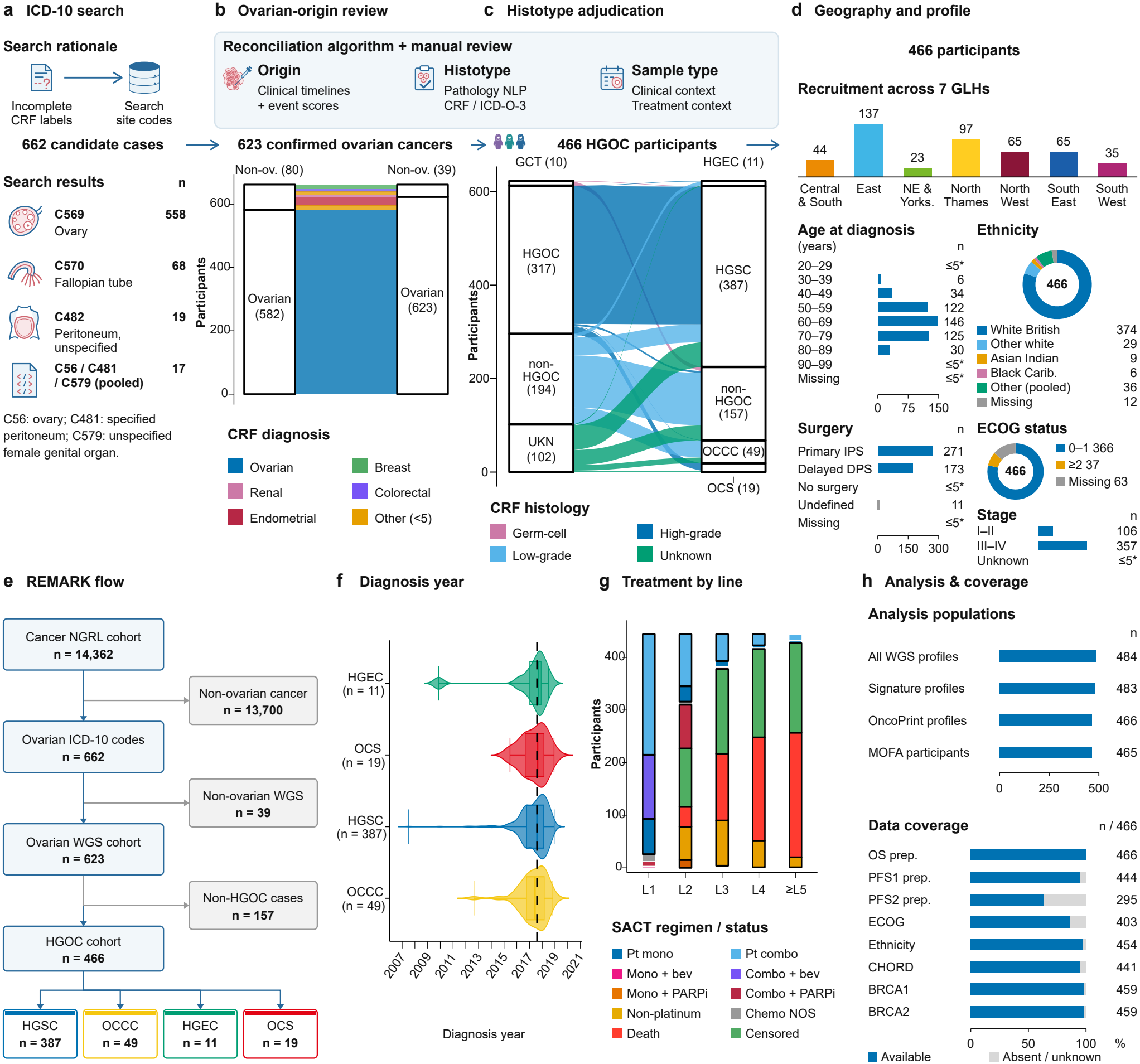
Cohort ascertainment, clinical reconciliation and routine-care coverage. **a–c**, Registry-code screening and reconciliation of tumour origin, histotype and sampling context identify 662 candidates, 623 ovarian cancers and 466 high-grade ovarian carcinoma (HGOC) participants. d, Recruitment across seven Genomic Laboratory Hubs and key demographics. e, REMARK selection flow from 14,362 cancer participants. f,g, Diagnosis year and treatment by line. h, Distinct analysis populations (484 WGS profiles, 483 signature profiles, 466 OncoPrint representatives and 465 MOFA profiles) and clinical/genomic annotation availability. Counts distinguish participants from specimens. Grey denotes missing/unknown information. The displayed ≤5 label follows source suppression, including complementary suppression, and is not always a numerical upper bound. IPS/DPS, immediate/delayed primary surgery; CRF, case report form; NLP, natural language processing; PARPi, PARP inhibitor; WGS, whole-genome sequencing.

**Extended Data Fig. 2.**
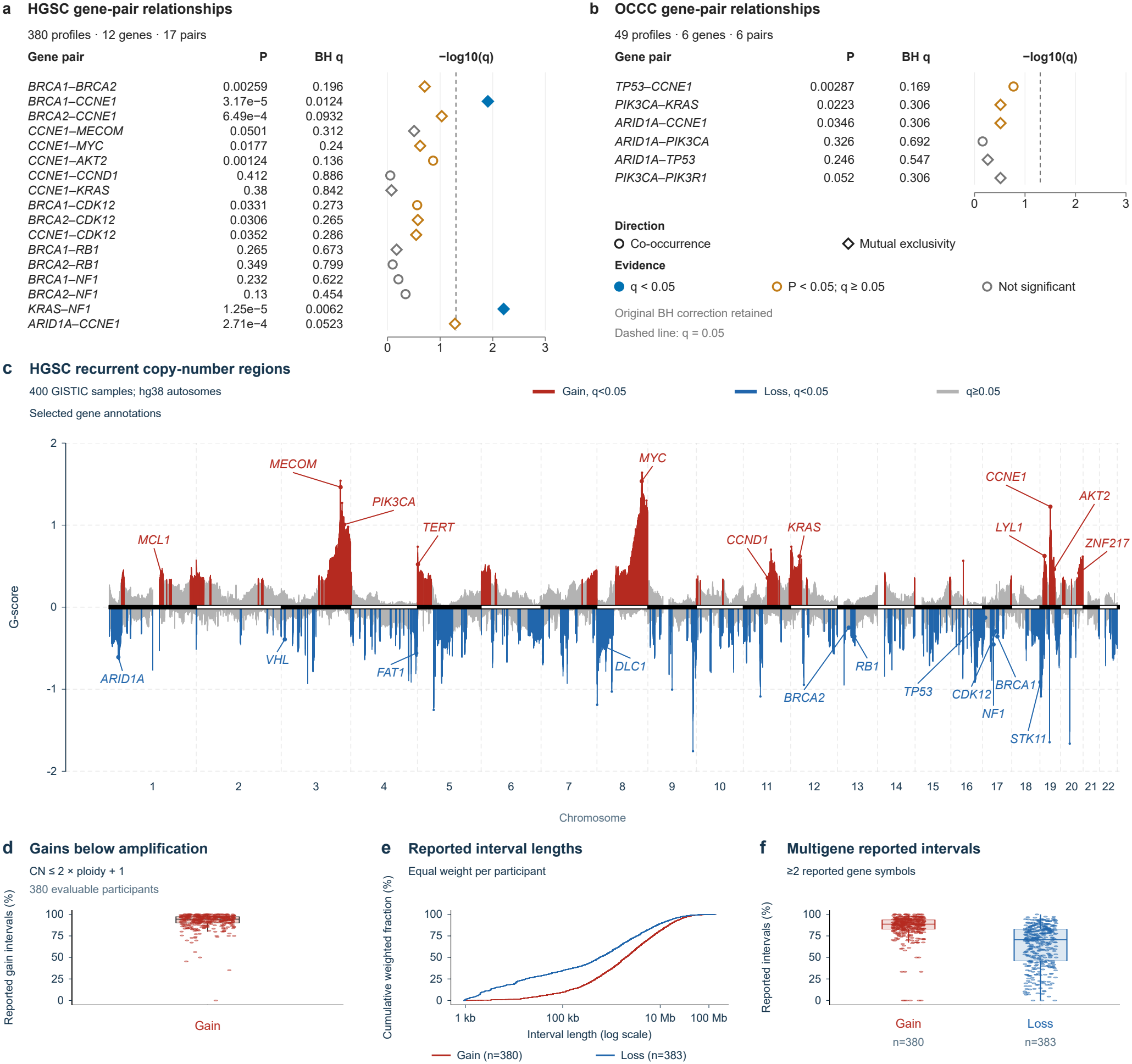
Gene-pair relationships and copy-number architecture. **a,b**, Selected Rediscover comparisons in high-grade serous (HGSC; n=380) and clear-cell carcinoma (OCCC; n=49). Circles/diamonds denote co-occurrence/exclusivity. Positions show −log10(q); colours distinguish BH-significant, nominal-only and nonsignificant results. BH correction covers 335,820 HGSC and 71,022 OCCC directional tests. Nine added pairs use the smaller saved directional P and its original q as a post hoc selection. c, Signed GISTIC scores in 400 HGSC samples: positive gains, negative losses; red/blue profiles denote regional q<0.05. *CCNE1*, *LYL1*, *NF1* and *BRCA1* are reported wide-peak members. d, Participant fractions of gains below the high-level amplification criterion (CN>2×ploidy+1). e, Participant-weighted interval-length distributions. f, Fractions of intervals containing at least two reported gene symbols. Gains/losses include 380/383 participants. In d,f, points are participants; boxes show medians/IQRs and whiskers extend to observations within 1.5 IQR. Reported intervals are distinct from GISTIC recurrent regions; gene labels do not establish causality.

**Extended Data Fig. 3.**
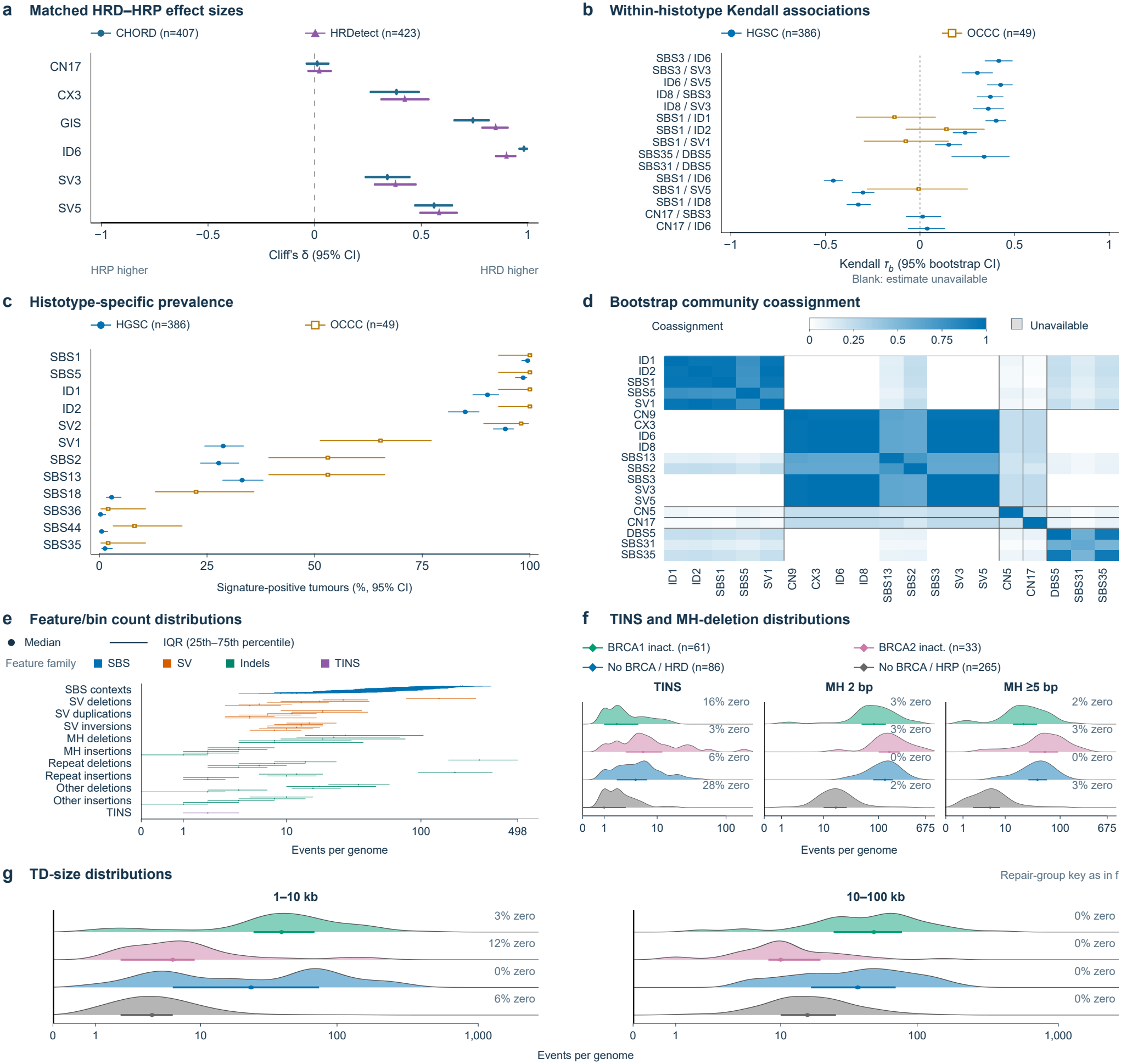
HRD-associated effects, histotype sensitivity and mutation products. **a**, HRD-minus-HRP Cliff’s δ with bootstrap 95% confidence intervals for six measurements (CN17, CX3, GIS, ID6, SV3 and SV5), using complete CHORD (n=407) or HRDetect (n=423) measurement sets. Positive values indicate higher measurements in HRD tumours. b, Prespecified within-histotype Kendall τ-b associations (HGSC n=386; OCCC n=49), with participant-bootstrap 95% intervals. c, Signature prevalence with Wilson 95% intervals. d, Bootstrap community co-assignment; diagonal cells show node presence and grey denotes unavailable estimates. e, Each point/bar represents one feature/bin’s participant median/IQR, not a pooled class total. f,g, Templated-insertion, microhomology-deletion and tandem-duplication count distributions. Axis labels report raw events per genome on log10(count+1)-spaced axes. Densities use positive counts; medians/IQRs include zeros. Finite sample sizes and zero percentages are shown. Recorded *BRCA1/2* inactivation includes partial/complete loss. Classifier-input overlap precludes independent validation, and separate histotype estimates are not tests of between-histotype differences.

**Extended Data Fig. 4.**
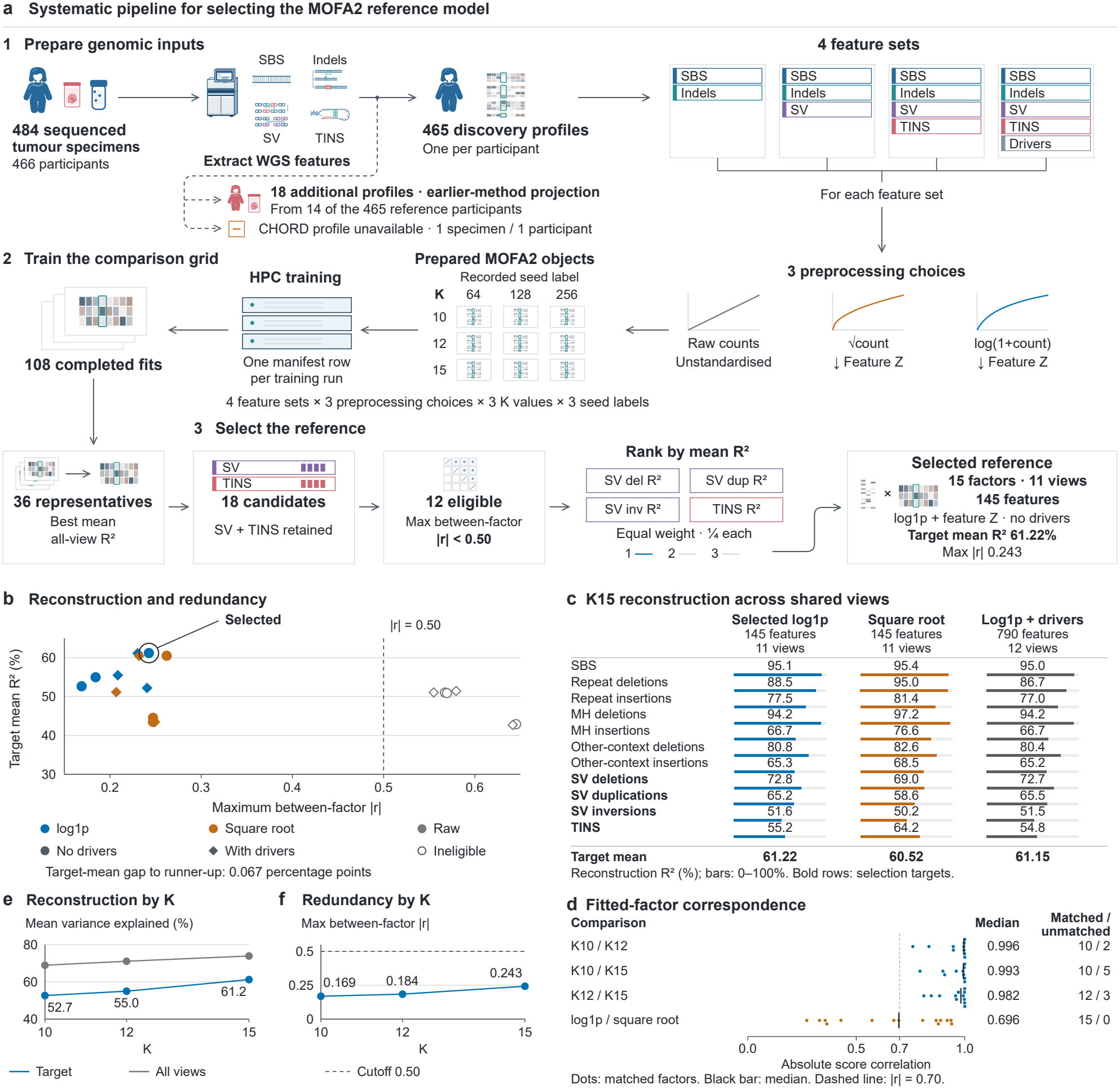
MOFA2 reference selection and fitted-model comparisons. **a**, Selection from 108 fits of 465 representative profiles across feature sets, preprocessing, ranks and recorded seed labels. Among 18 models that included SVs and TINS, 12 met the between-factor correlation threshold (maximum |r| < 0.50). The selected 15-factor model used log1p-transformed, standardised counts and explained a mean 61.2% of the variance across the four equally weighted target views. b, All 18 representatives; open symbols fail redundancy screening and the ring marks selection. c, Shared-view reconstruction in three 15-factor models. d, All 47 saved matched-factor absolute score correlations across rank/preprocessing comparisons; bars show medians. e,f, Reconstruction and maximum factor correlation for matched 10-, 12– and 15-factor models. Comparisons use fitted discovery data. SV, structural variant; TINS, templated insertion.

**Extended Data Fig. 5.**
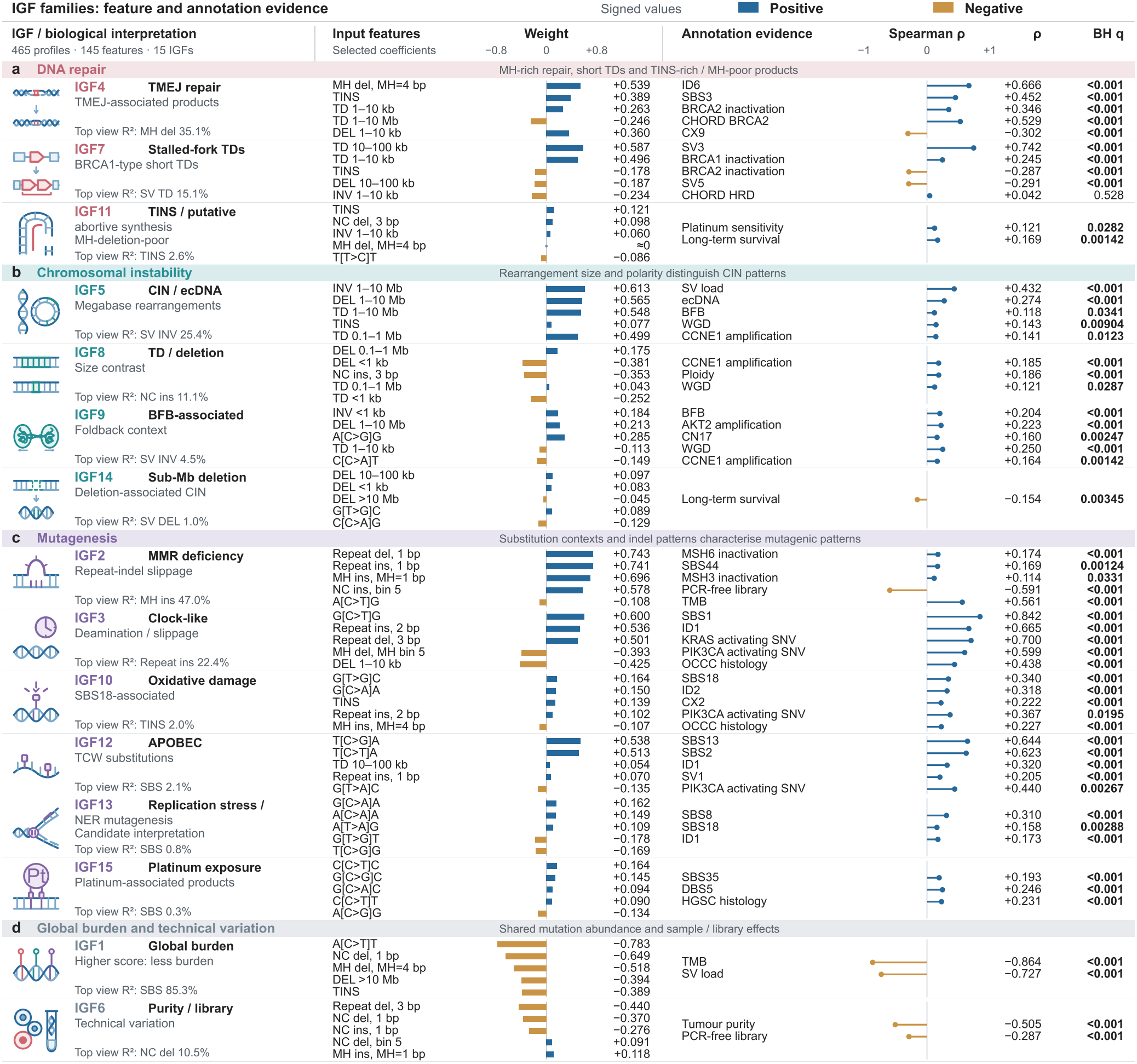
Feature and annotation evidence for four IGF families. **a–d**, DNA repair, chromosomal instability, mutagenesis and global-burden/technical families among 15 IGFs derived from 465 profiles and 145 features. Families summarise signed product patterns, view reconstruction and annotation coherence. Each row shows five selected feature weights and up to five Spearman correlations with annotations. Top-view R² is the largest saved factor/view reconstruction percentage and is not additive. Blue/ochre denote positive/negative values. Continuous annotations use asymptotic tests. Binary indicators use 9,999 label permutations. Pairwise N ranges from 47 to 465. Bold q<0.05 follows BH correction across all 945 tests. Full coefficients and associations are in Source Data.

**Extended Data Fig. 6.**
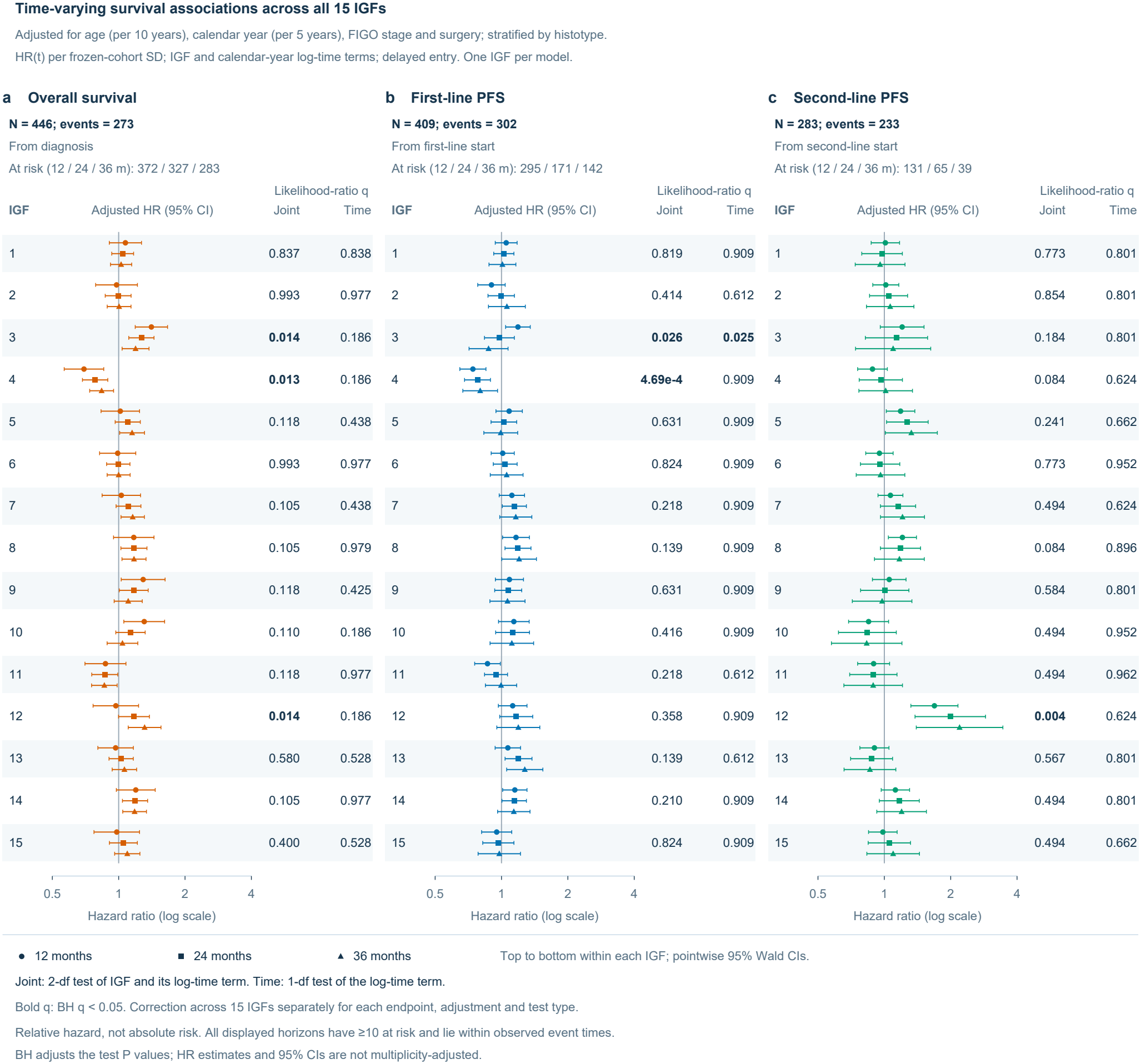
Time-varying survival associations across all 15 IGFs. **a–c**, Clinically adjusted associations with OS, PFS1 and second-line PFS, respectively; participants/events are 446/273, 409/302 and 283/233. Separate delayed-entry Cox models include each IGF and its log-time interaction, adjusting for age, calendar year, FIGO stage and primary surgery, with a calendar-year time interaction and histotype stratification. Circles, squares and triangles denote 12-, 24– and 36-month HRs per frozen-cohort standard deviation; whiskers show pointwise 95% Wald confidence intervals. Endpoint origins and supported risk counts are shown. Joint q tests the IGF main and time terms together (two-degree-of-freedom likelihood-ratio test); Time q tests the time term alone (one degree of freedom). Benjamini–Hochberg correction covers 15 planned factors separately within each endpoint, adjustment and test type; bold q<0.05.

**Extended Data Fig. 7.**
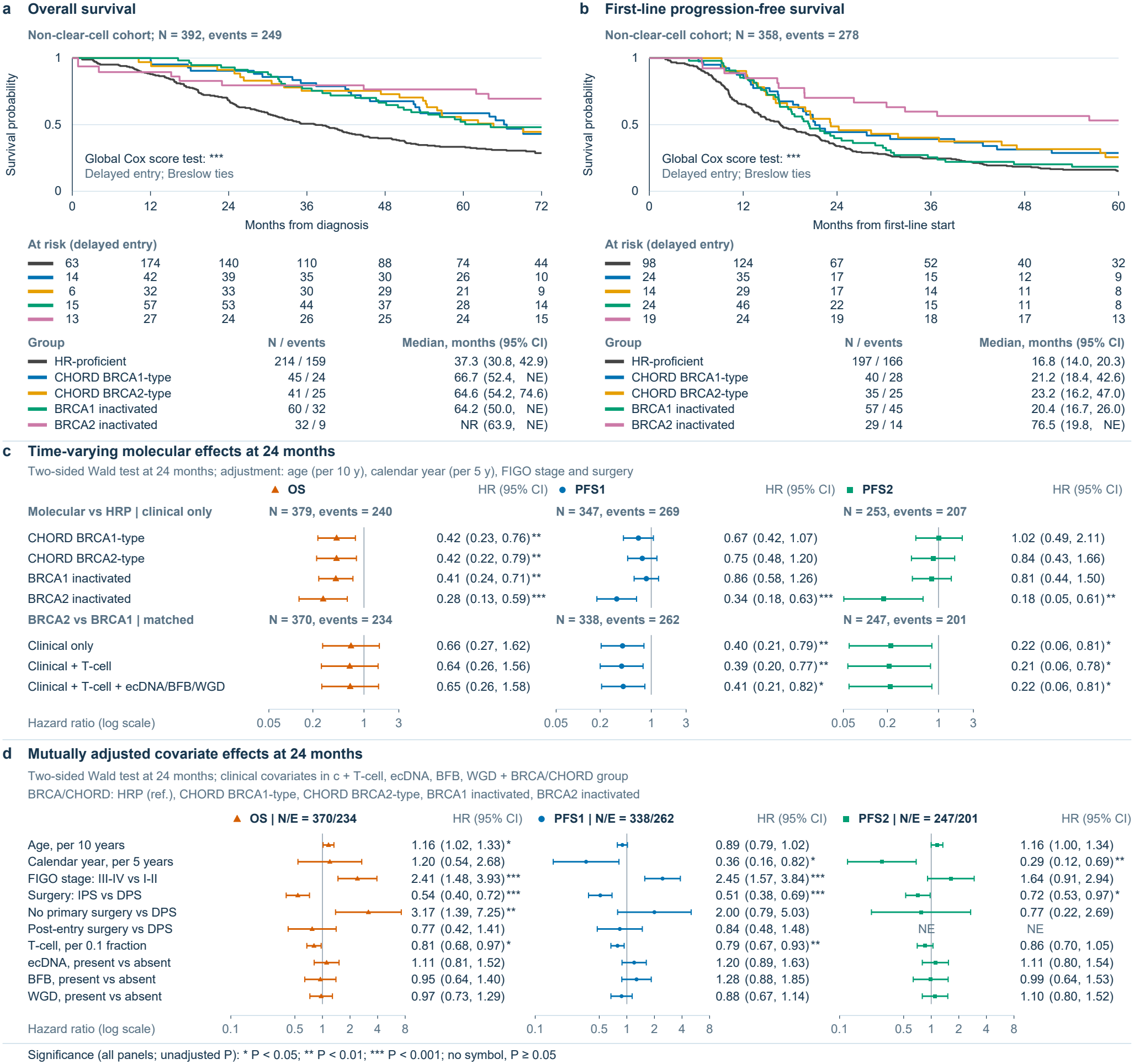
Clinical outcome benchmarks by *BRCA* and CHORD status. **a,b**, Delayed-entry Kaplan–Meier overall survival (OS; 392 participants/249 events) and first-line progression-free survival (PFS1; 358/278) in the non-clear-cell cohort. CHORD-only groups have no recorded *BRCA1/2* inactivation. Risk counts can increase because of delayed entry. c, Molecular-group hazard ratios (HRs) at 24 months, including clinically adjusted comparisons with HR-proficient tumours and matched *BRCA2*-versus-*BRCA1* comparisons with additional molecular adjustment. d, Expanded-model covariate effects. Clinical adjustment includes age, calendar year, FIGO stage and surgery; expanded models add T-cell fraction, ecDNA, BFB and WGD. Molecular-group and calendar-year effects include log-time terms. Model-specific populations are shown. Points and whiskers denote HRs and pointwise 95% Wald confidence intervals. Global tests in a,b are unadjusted Cox score tests; c,d use raw two-sided Wald tests at 24 months (*P<0.05, **P<0.01, ***P<0.001). Post-entry surgery denotes a recorded surgery date after analysis entry, not missing surgery. NR, median not reached; NE, not estimable.

**Extended Data Fig. 8.**
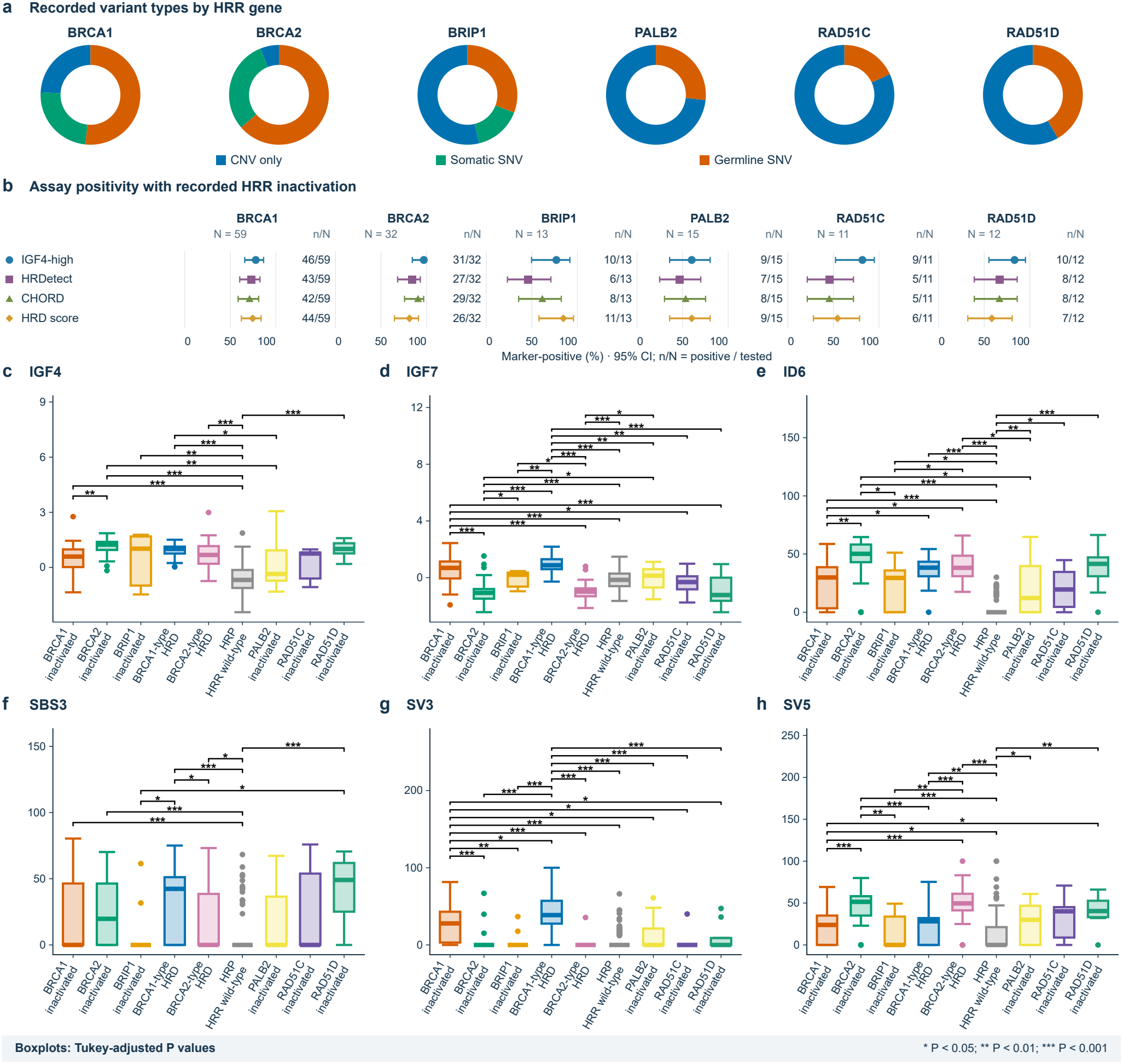
HRR-gene alterations, biomarker capture and mutational features. **a**, Recorded variant-type composition for *BRCA1*, *BRCA2*, *BRIP1*, *PALB2*, *RAD51C* and *RAD51D*. b, IGF4-high, HRDetect, CHORD and HRD-score positivity within overlapping gene-inactivated strata (N=59, 32, 13, 15, 11 and 12, respectively). Points/whiskers show percentages/Wilson 95% confidence intervals; n/N gives positive/tested participants. c-h, IGF4, IGF7, ID6, SBS3, SV3 and SV5 distributions across the six gene groups, *BRCA1*-type HRD, *BRCA2*-type HRD and source-labelled HRR-gene-wild-type HRP. Source boxplots and comparison annotations are retained. Asterisks denote Tukey-adjusted P values (*P < 0.05, **P < 0.01, ***P < 0.001). The sample counts in panel b apply only to the biomarker proportions shown there. HRR, homologous-recombination repair; HRD/HRP, deficient/proficient.

**Extended Data Fig. 9.**
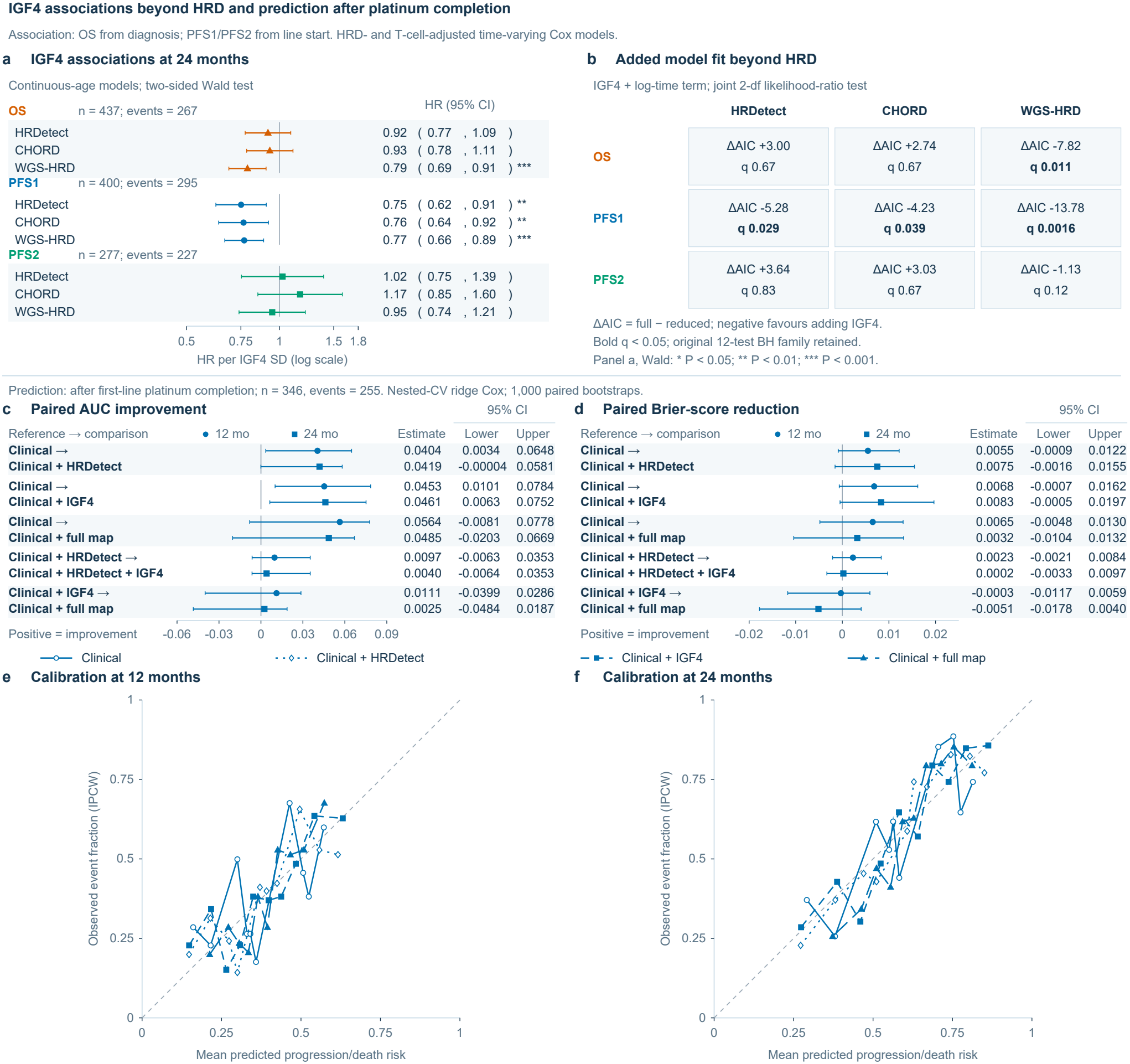
IGF4 associations beyond HRD and prediction after platinum completion. **a**, IGF4 HRs at 24 months per frozen-cohort standard deviation; whiskers, pointwise 95% Wald confidence intervals. OS, PFS1 and PFS2 include 437/267, 400/295 and 277/227 participants/events. Models include delayed entry, histotype stratification, age, calendar year, stage, surgery, T-cell fraction and HRD adjustment, with IGF4, HRD and calendar-year time interactions. HRDetect uses its lower 5% bootstrap bound. Asterisks indicate raw two-sided Wald P values (*P<0.05, **P<0.01, ***P<0.001). b, Joint likelihood-ratio tests for adding IGF4 main/time terms; q retains the original 12-test Benjamini–Hochberg family. ΔAIC is full minus reduced. c,d, Paired AUC improvements and IPCW Brier reductions at 12/24 months after platinum completion (346 participants/255 events). Nested-cross-validated ridge Cox models use clinical predictors alone or with the indicated molecular scores. Whiskers are approximate 95% percentile intervals from 1,000 paired participant pipeline bootstraps; positive differences favour the comparison model. e,f, Descriptive calibration of mean held-out risks in ten quantile bins, with IPCW observed fractions and ideal-calibration diagonals. Clinical predictors include age, calendar year, stage, histotype and surgery. Validation is internal and conditional on the fixed representation and prior IGF4 selection.

**Extended Data Fig. 10.**
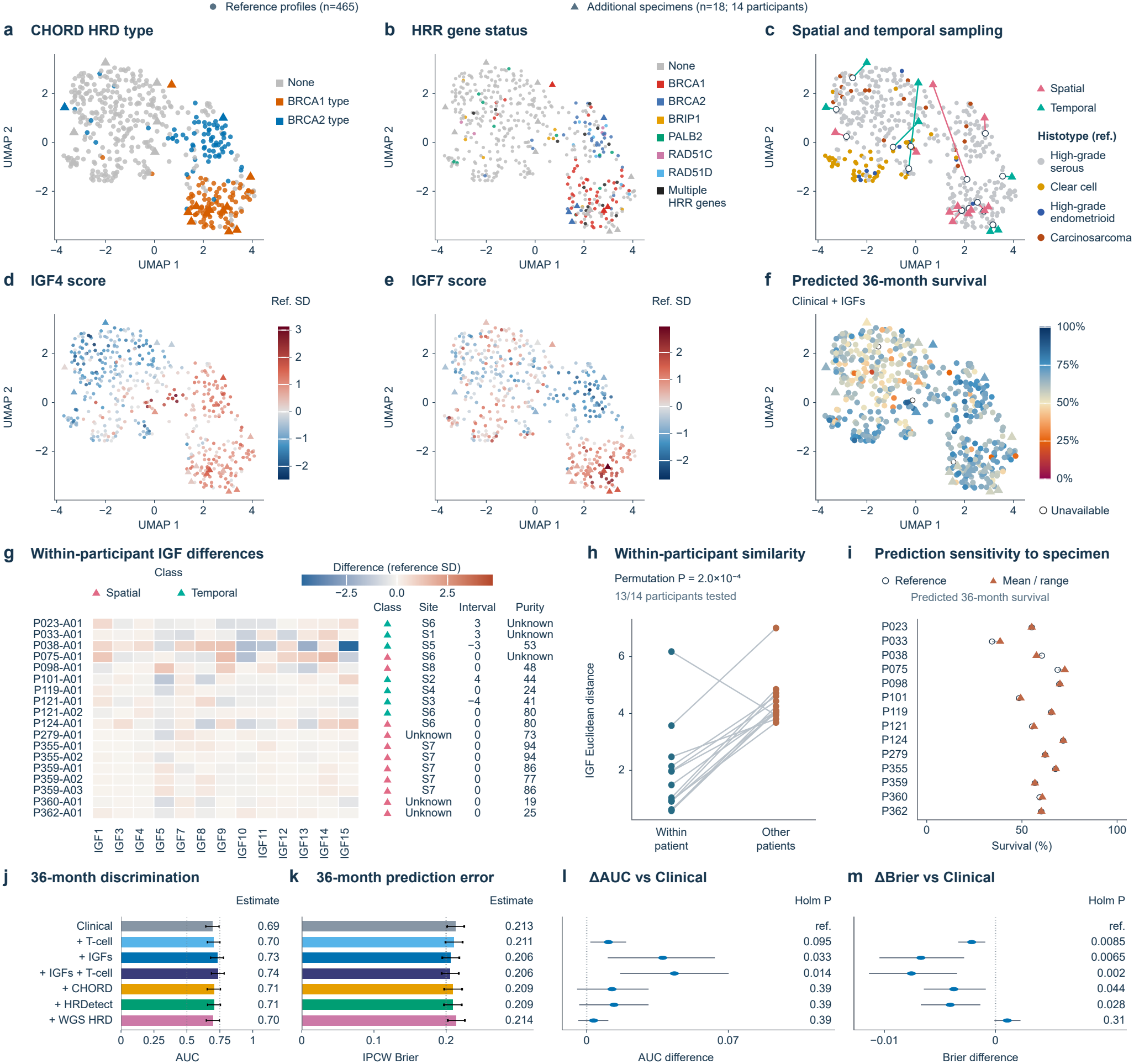
Specimen variation and exploratory survival prediction in IGF-Map. **a–f**, Shared UMAP of 465 reference profiles and 18 additional specimens from 14 participants, coloured by CHORD type, recorded HRR status, sampling/histotype, IGF4, IGF7 and predicted 36-month survival after specimen collection. White circles with dark-grey outlines indicate three unavailable predictions. g, Additional-minus-reference differences across the 13 displayed IGFs, with recorded specimen annotations. h, We compared each additional specimen’s distance to its own reference with its median distance to other participants’ references of the same histotype. The two-sided permutation test kept each participant’s specimens together (13 participants, P = 2.0 × 10⁻⁴). i, Genomic-substitution sensitivity with reference clinical covariates, time origin and held-out fit fixed; triangles show participant means and bars specimen ranges. j,k, Held-out 36-month AUC and IPCW Brier score with 95% patient-bootstrap intervals. l,m, Augmented-minus-clinical differences, with unadjusted percentile intervals and paired bootstrap-Wald P values Holm-corrected across 12 contrasts. Comparisons condition on fixed held-out predictions without refitting.

**Extended Data Fig. 11.**
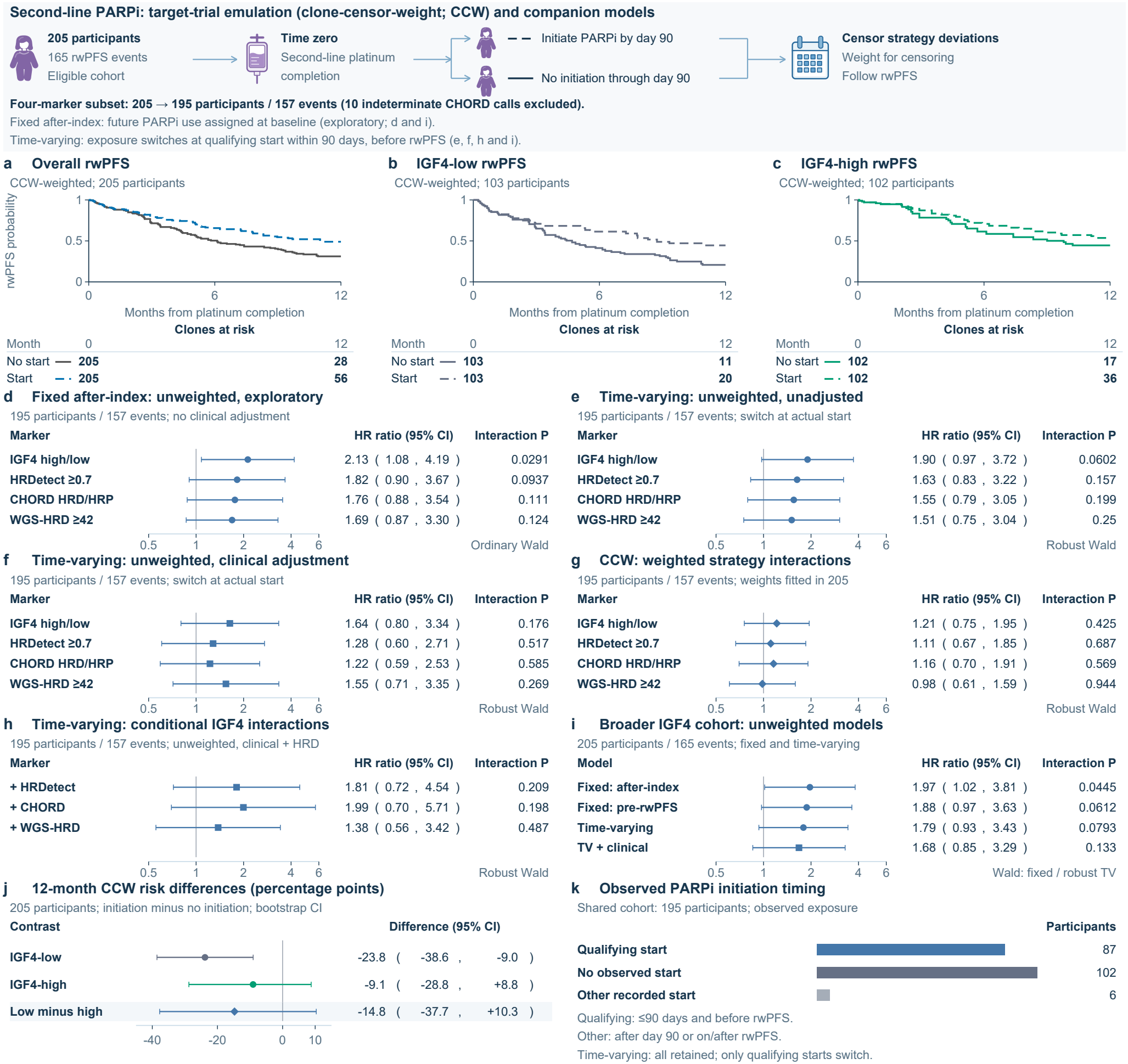
Second-line PARPi strategies and biomarker interactions. Time zero is second-line platinum completion. The original cohort comprises 205 participants/165 rwPFS events; excluding indeterminate CHORD calls gives the shared four-marker cohort of 195/157. a–c, Clone–censor–weight estimates of real-world progression-free survival in all eligible participants (a, n = 205) and in the IGF4-low (b, n = 103) and IGF4-high (c, n = 102) groups. Saved clone-censor-weighted (CCW) rwPFS curves overall and by frozen-median IGF4 group, comparing PARPi initiation by day 90 with no initiation through day 90. Risk tables count clones. d–g, Interaction HR ratios in the shared cohort from fixed after-index, unadjusted time-varying, adjusted time-varying and CCW models. Fixed after-index exposure assigns future initiation at baseline and is susceptible to timing bias; time-varying exposure switches at a qualifying start within 90 days and before rwPFS. h, Clinically adjusted IGF4 interactions conditional on HRD-marker interactions. i, Four IGF4 models in the full 205-participant cohort. j, Twelve-month CCW event-risk differences, with full-refit percentile bootstrap 95% confidence intervals; negative differences favour initiation. k, Observed exposure-timing categories. Forest whiskers show 95% confidence intervals. Displayed P values are raw two-sided ordinary or participant-clustered robust Wald tests, as labelled. Clinical adjustment includes age, year, prior platinum-free interval, stage, surgery, histotype, ECOG, regimen and specified missingness indicators. Observational models and CCW strategies estimate different quantities.

**Extended Data Fig. 12.**
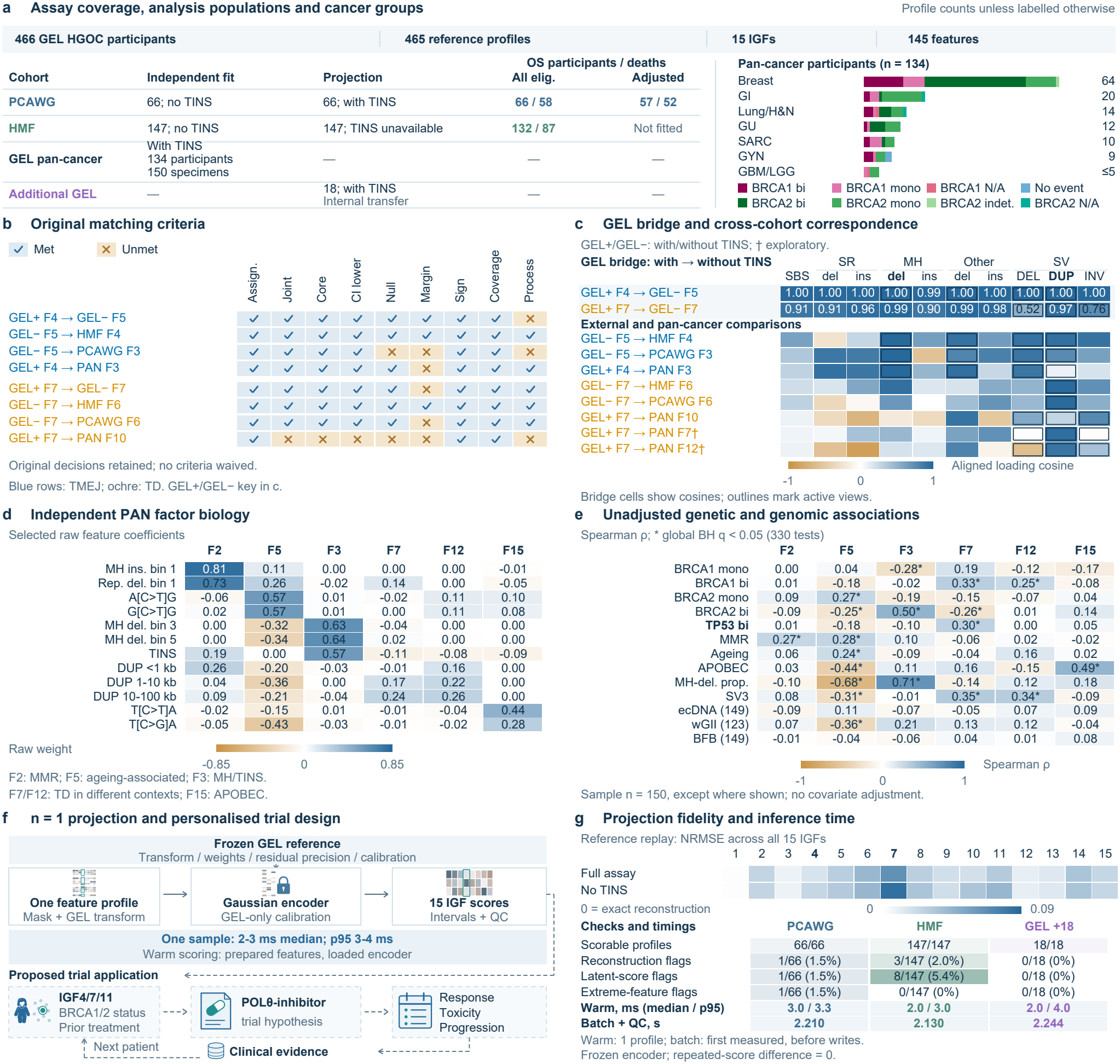
Cross-cohort correspondence, biological context and frozen projection. **a**, Assay coverage and analysis populations, with BRCA-coloured pan-cancer composition (134 participants); participant, specimen and profile counts have distinct scopes. Bi/mono, biallelic/monoallelic; N/A and indeterminate retain source definitions. Unavailable TINS is not zero. b, Original decisions for eight comparisons across nine criteria: global assignment, joint/core loading similarity, 95% feature-bootstrap lower bound, loading-label null test, match margin, sign anchor, loading coverage and process gate. No failed criteria are waived. c, Signed view-level loading cosines, including the GEL with/without-TINS bridge; outlines identify active views. PAN-F7/F12 comparisons are exploratory. Shared-view agreement does not establish TINS dispensability. d,e, Selected raw PAN weights and unadjusted Spearman correlations; * denotes Benjamini–Hochberg q<0.05 across 330 tests. Binary annotations use 9,999 label permutations; continuous annotations use asymptotic tests. These associations do not establish *TP53* dependence. f, Implemented Gaussian projection and a proposed n=1 trial pathway for Pol θ inhibitors; dashed links indicate research proposals, not validated response prediction. g, Normalised root-mean-square errors show recovery of all 15 IGFs in 465 reference tumours rescored with the features available in each cohort. Reference-tail flags and scoring times are shown for 66 PCAWG, 147 HMF and 18 additional 100KGP profiles. All were scorable.

